# Age-associated enhancer dynamics and their impact on cardiac gene regulation

**DOI:** 10.64898/2026.12.10.772221

**Authors:** Tushar Patel, Konstantin Riege, Changxin Wang, Steve Hoffmann, Alena van Bömmel

## Abstract

Enhancers are cis-regulatory elements that control context-dependent gene expression. Here, we investigate age-related changes in enhancer activity and their potential impact on gene expression. We identify enhancers that undergo significant age-related changes in activity (AEs) including changes that are conserved across tissues. In the aging heart, we identify substantial changes in enhancer activity and provide evidence implicating ETS transcription factors in activated age-associated enhancers. Conversely, AP-1 family transcription factors are associated with enhancers that become less active with age, suggesting a potential role in enhancer decommissioning. Our findings further indicate that DNA methylation may act as an effector shaping the enhancer regulatory landscape activity. We particularly identify several AEs linked to human cardiac pathology, including enhancers associated with the cardiac-critical genes such as the myosin *MYH6* and *MYH7*. At one such locus, we further discover a potential regulatory role of enhancers in an age-dependent myosin gene expression switch.

## Introduction

Aging is associated with the deregulation of multiple biological processes, commonly referred to as *hallmarks of aging* [1]. At the transcriptomic level, aging is associated with significant expression changes in hundreds of genes in humans and mice [2][3][4]. These alterations can lead to the convergence of transcriptomes across distinct tissue types, ultimately contributing to a global loss of cellular identity [5]. Thus, gene expression alterations may occur early in the cascade of events leading to age-associated dysregulation.

In turn, a complex interplay of cis-regulatory elements (CREs), such as promoters and enhancers, regulates gene expression [6]. In particular, distal enhancers are thought to fine-tune gene expression by looping chromatin to contact promoters, thereby facilitating transcriptional activation by recruiting RNA polymerase II to these sites [6][7][8]. Studies in multiple tissues and species, e.g., human whole blood, umbilical vein endothelium, or mouse stem cells, have shown that chromatin regions with the greatest accessibility changes during aging or senescence are enriched for enhancers [9][10][11][12]. Likewise, pioneer transcription factors (TFs), such as the AP-1 family, that establish active enhancers after binding to closed chromatin have been associated with aging [31][46]. Typically, such interactions are also associated with hypomethylated DNA [13]. Therefore, it is interesting to measure or predict the activity of such enhancers during aging.

Active enhancers are often bound by specific co-activators such as EP300 [14], produce small non-coding eRNAs [15], and carry distinctive histone modifications (HMs) such as H3K4me1 and H3K27ac [16]. Combined with DNase hypersensitivity (DNase-seq) or transposase-accessible chromatin (ATAC-seq) assays, these HMs have been used in the literature to identify and annotate enhancer activity quantitatively [17][18][19]. The random-forest classifier CRUP (Condition-specific Regulatory Units Prediction) has recently been shown to perform remarkably well in predicting de novo enhancer activity at the whole-genome level across cell types and even in different species using HM marks [20][21][22].

To systematically assess the dynamics of enhancer activity during aging, we used the CRUP enhancer prediction algorithm [20] on publicly available H3K27ac, H3K4me1, and H3K4me3 profiles from 166 human samples across 34 tissues. After identifying age-differential enhancers (AEs), we examined multiple regulatory layers, including chromatin accessibility, DNA methylation, and transcription factor motifs, in enhancers that changed with age. We then linked these changes to genes potentially affected by the age-associated changes.

## Results

### Enhancer activity predictions

To identify enhancer regions genome-wide and simultaneously assess enhancer activity, we used CRUP enhancer prediction (CRUP-EP) [20] in 100-bp genome-wide bins, using HM (H3K27ac, H3K4me1, and H3K4me3) data from 34 human tissues across the human lifespan from ENCODE [54]. The ENCODE cohort, including all three HM profiles from the same biosample, covers n=166 individuals, with the most abundant tissue being heart (n=28), followed by lungs (n=12) and muscle (n=11). The analyzed cohort comprised 77 females and 86 males, and ranged from embryonic (∼3 fetal months) to late life (84 years) **(Supplementary Fig. 1, Table 1)**.

Next, we defined a reference enhancer set of 199,496 regions (mean length of ∼518 bp) by merging and filtering [27] the genome-wide CRUP-EP activity bins, as detailed in the Methods section **(Fig. 1)**. We compared this reference enhancer set with the FANTOM5 database [23][24] and observed an ∼3-fold increased signal of FANTOM5-annotated enhancers within our predictions compared to the surrounding 5 kb genomic neighborhood **(Supplementary Fig. 2a)**. Likewise, our reference enhancer set showed 2.5-fold enrichment of EP300 occupancy, a histone acetyltransferase protein known to mark active enhancers [25], compared to the background sequences **(Supplementary Fig. 2b)**. The chromHMM-derived chromatin state annotations [26] classified ∼65% of our reference regions as either active enhancers (EnhA), weak enhancers (EnhWk), or transcribed enhancers (TxEnh) **(Supplementary Fig. 3)**. The reference enhancer regions were found to be localized mainly upstream of transcription start site (TSS), within gene bodies and downstream of TSS **(Supplementary Fig. 2c)**.

**Figure 1:**
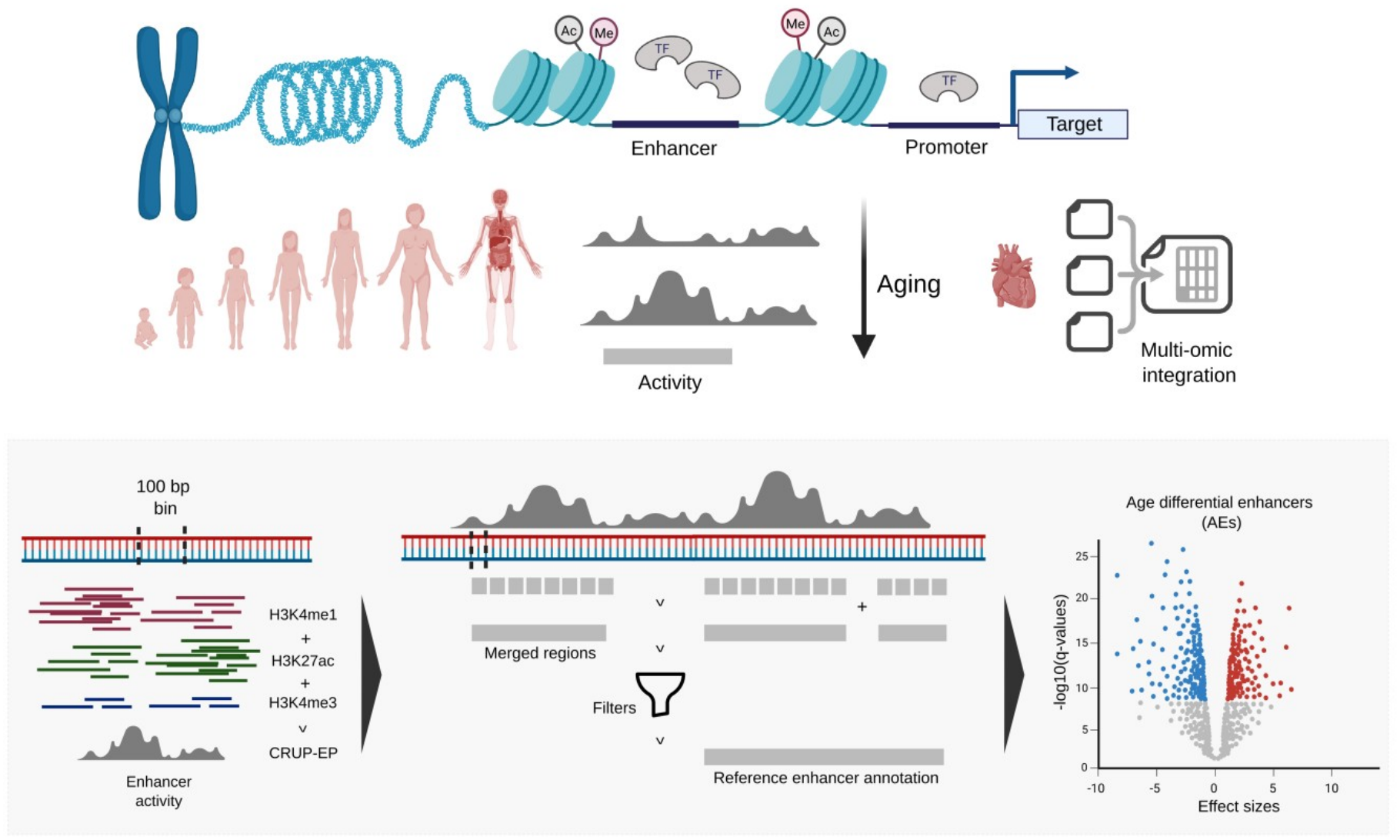
Top: Schematic for the overall study design. Bottom: Schematic for the analysis workflow.

### The enhancer landscape is conserved in tissues during aging

Next, we analyzed the tissue specificity of our reference enhancer regions. Consistent with previous reports [23][28], our unsupervised analyses suggest a strong tissue specificity of enhancer activity. A principal component analysis (PCA) based on the activity of the 199,496 reference enhancers separated heart, brain, and hippocampal samples from other tissues **(Supplementary Fig. 4)**. Likewise, the hierarchical agglomerative clustering grouped the individual samples by tissue identity and molecular/biological function **(Fig. 2)**. For instance, most of the muscle samples co-clustered with heart tissues, potentially reflecting their functional similarity. The cluster of extraembryonic tissues (amnion, chorion, placenta) may also reflect a common trophoblast origin. Notably, the enhancer activity profile of the only pathological sample, a parathyroid adenoma, still clustered within its tissue of origin. Taken together, enhancer activity showed a high degree of tissue specificity. The activity profile was comprehensively maintained during aging, and we observed no apparent separation or clustering of distinct age groups.

**Figure 2:**
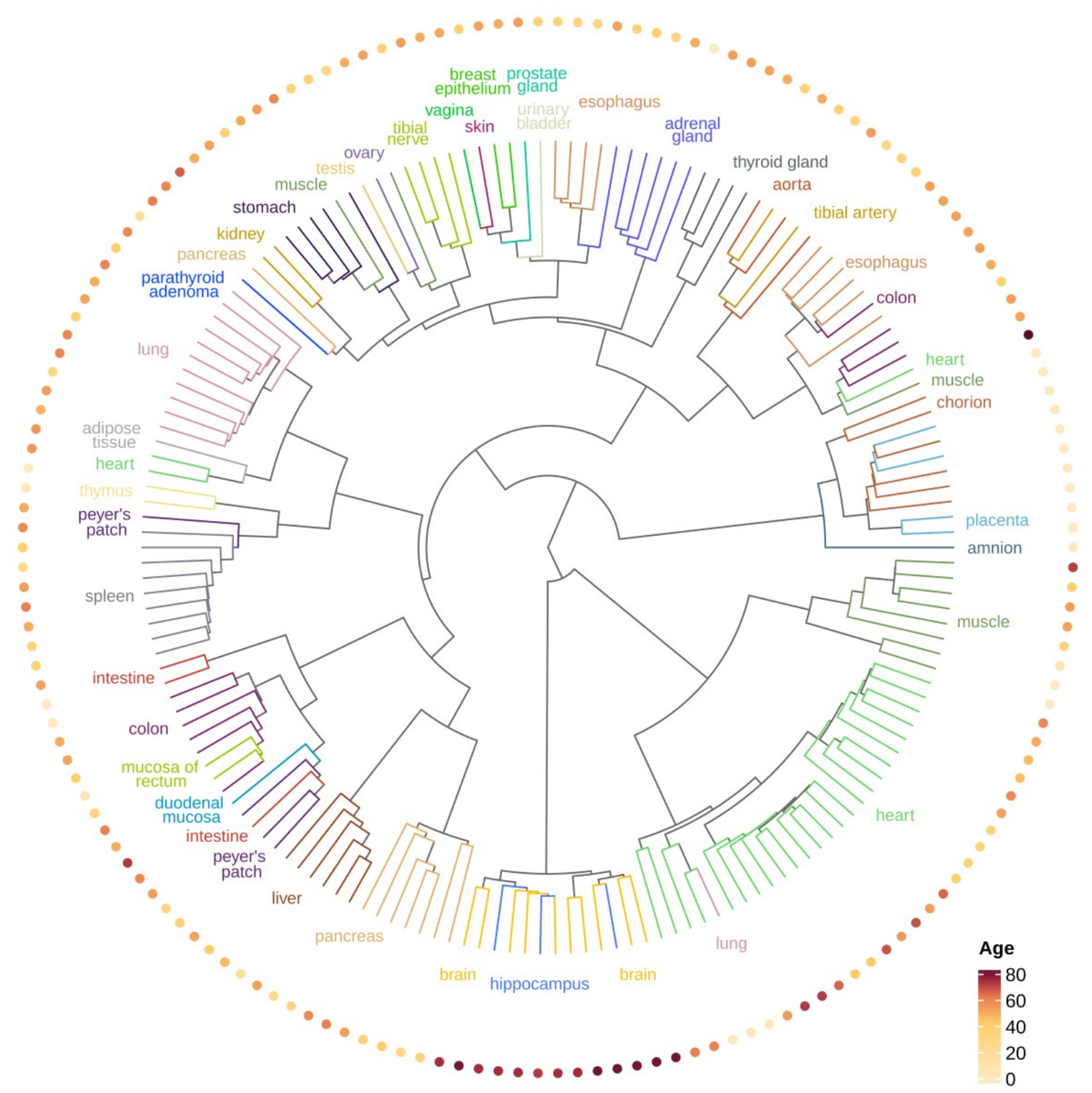
Hierarchical agglomerative clustering on sample enhancer activity-based distance matrix (1 - r).

### Identification of pan-tissue aging enhancers (AEs)

To investigate enhancer dynamics during aging, we aimed to identify reference enhancer regions that undergo significant age-related changes in activity (see Methods)-hereafter referred to as aging enhancers (AEs). To this end, we modeled enhancer activity as a linear function of age while controlling for tissue type. From the 199,496 reference enhancer set across 129 healthy samples spanning 18 tissues **(Fig. 3A)**, we identified 2358 AEs (1.2%) with a significant activity change (padj <0.05, BH correction) **(Fig. 3B, Table 5)**. The enhancer activity changes were modeled per year, the overall effect sizes remained moderate, with the strongest activation observed on chr6:28,353,401–28,354,000 bp, with an effect size of 0.007 per year (BaseMean: 0.37; adjusted P = 2.34 × 10⁻⁴). This enhancer is located in the first intron of *ZKSCAN3* (Zinc Finger with KRAB and SCAN domains 3). Conversely, the strongest age-deactivated enhancer was located on chr1:25,707,901–25,708,200 bp, with an effect size of −0.004 per year (BaseMean: 0.12; adjusted P = 3.77 × 10⁻⁴). This enhancer was found in the intronic region of the *MAN1C1* (Mannosidase Alpha Class 1C Member 1) gene. Overall, we identified 1.7-fold more enhancers that lost activity during aging (n = 1,490; ∼62%) than those that gained activity (n = 868; ∼38%).

**Figure 3:**
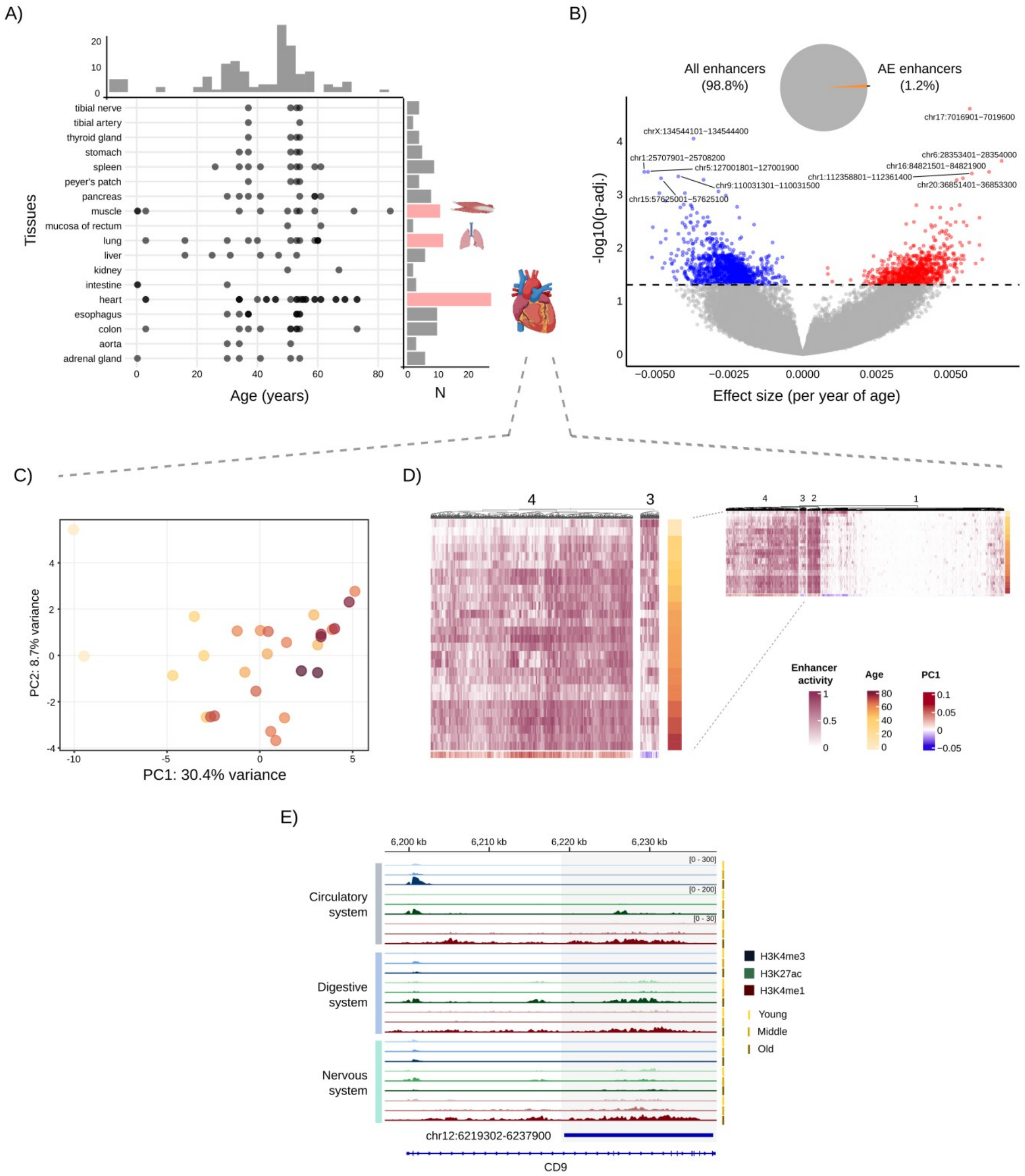
A) Sample distribution of the cohort for the differential analysis. **B)** Volcano plot showing enhancer elements, with effect size on the x-axis and p-adj values on the y-axis. The top 10 activated and deactivated enhancers are labeled. The pie chart indicates the fraction of significant enhancers (p-adj < 0.05) among all reference enhancers. **C)** PCA plot of heart tissue samples (n=28) based on the AE activity. **D)** Heatmap of the AE enhancer activity across heart samples sorted by age, magnified for cluster 3 (deactivated with age) and 4 (activated with age). The column annotation (PC1) represents the magnitude of the first principal component loadings. **E)** Example of an AE enhancer on chr12:6,219,301-6,237,900. The hg38 genomic tracks showing changes in HM profiles (H3K4me3 in blue, H3K27ac in green and H3K4me1 in red) with age (from young on top to old in bottom) from merged ChIP-seq profiles (N >1, with exception of nervous young H3K27ac, **Table 2**) across the three organ systems.

Given that HMs have previously been shown to exhibit clock-like dynamics during aging [29], we attempted to develop a multi-tissue aging clock using the AE activities. However, our epigenetic clock built on multi-tissue enhancer activity yielded a large prediction error of ∼16.2 years (95% CI: 19.3 to 36.1 years) when applied to samples excluded from the training set **(Supplementary Fig. 5a)**. Brain and hippocampal samples yielded the worst prediction, under-performing a random predictor (MdAE ∼60.6 years). A cross-validation test with comprehensive feature engineering yielded an MdAE of ∼11.5 years, a correlation of ∼0.47, and RMSE of ∼16.97 years **(Supplementary Fig. 5b)**, which is relatively low performance compared to our previous work providing one of the best chronological age estimators with errors of ∼2 years of age [30]. Taken together, the data indicate that enhancer tissue specificity and the high variability of enhancer activity require larger sample sizes to build a suitable age-prediction model based on AEs.

In contrast, PCA based on AE activity revealed a pronounced age-related separation along the first principal component (PC1) for the three most represented tissues in the study: heart (N=28, **Fig. 3C**), lung (N=12), and muscle (N=11) (**Supplementary Fig. 6**). This age-associated gradient was most prominent in heart samples, where PC1 accounted for approximately 30% of the total variance. We further visualized the AE activity in the heart on a heatmap, clustering them into four distinct groups (**Supplementary Fig. 7, Fig. 3D**). For the two biggest clusters, Cluster 1 (n=1,565; ∼65% of all AEs) predominantly comprised enhancers with limited activity across heart samples, whereas cluster 4 (n=622; ∼25%) was characterized by increasing enhancer activity with age. In contrast, the smaller cluster 3 (n=58; ∼2.5%) comprised enhancers whose activity decreased with age, consistent with their respective PC1 loading. As an example, an AE from cluster 4 on chr12:6,219,301-6,237,900 bp located in an intron of CD9 gains H3K4me1 and H3K27ac marks with age not only in the circulatory system, including the heart, but also across the tissues of the digestive and nervous systems **(Fig. 3E, Table 2)**. A globally analogous pattern of age-associated AE activity was observed in lung and muscle tissues (**Supplementary Fig. 7**).

### AEs in heart during aging

Next, we examined the enhancer activity dynamics during aging, focusing on the heart samples being the most abundant tissue in the cohort covering a broad age range (n=28, **Fig. 4A)**. After partitioning the samples into seven age bins (3, 34, 40-46, 51-55, 56-59, 61-66, and 69-73 years), we performed an iterative unsupervised clustering of the enhancer activities of 2358 AEs, resulting in 13 trajectory clusters (C1 to C13) **(Fig. 4B, Supplementary Fig. 8, Table 6)**. The majority of clusters exhibited non-linear changes in activity, often characterized by transient changes during mid-life. Age-deactivated enhancers clustered in C1 and C10, while activated enhancers were found in C2, C3, and C6. Notably, the greatest change in enhancer activity occurred between early and mid-life in C1, C3, and C6 **(Fig. 4C)**. C2 shifted only after age 44, potentially indicating a mid-to-late-life transition. In contrast, C10 was deactivated more gradually over the entire lifetime.

**Figure 4:**
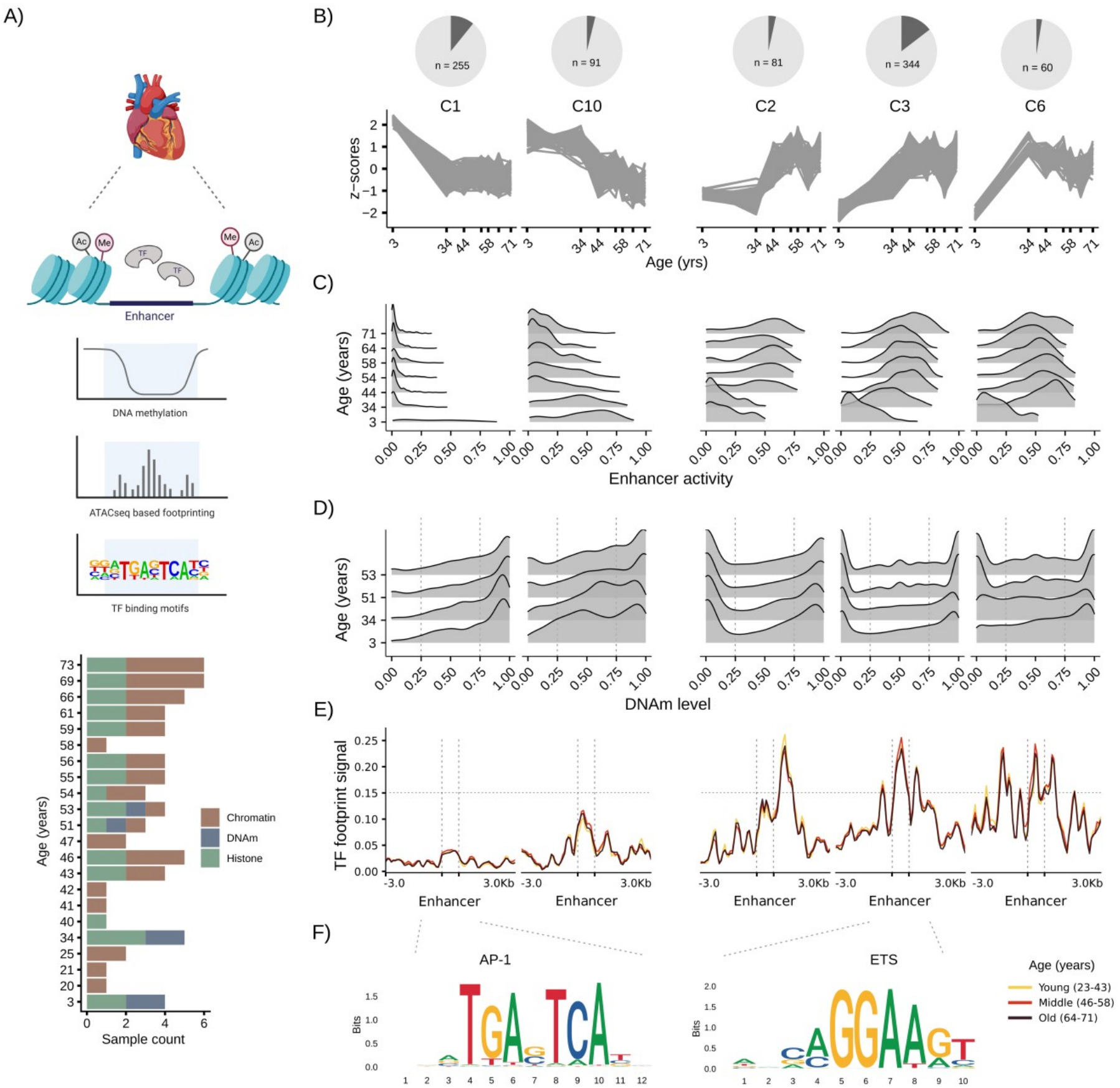
A) Top: Schematic overview of the multi-omics analysis of AE enhancer activity in heart tissue. Bottom: Age distribution of samples representing the different omics profiles included in the analysis. **B)** Enhancer activity z-scores (y-axis) plotted against age (x-axis) for selected heart AE enhancer clusters. Pie charts represent the fraction of AE enhancers within each cluster relative to the total number of AE enhancers. **C)** Enhancer activity densities (x-axis) plotted against age (y-axis) for the respective clusters. **D)** DNA methylation (DNAm) levels (x-axis) plotted against age (y-axis) for the corresponding clusters. Dotted lines indicate the first and fourth quartile of DNAm levels. **E)** Average ATAC-seq footprint intensity profiles for the respective enhancer clusters. Colors represent age groups as indicated in the legend. **F)** Consensus transcription factor motifs enriched in each cluster, identified using HOMER.

To further investigate enhancer trajectory dynamics, we analyzed DNA methylation (DNAm) and TF footprinting profiles at AEs from aging heart samples (see Methods [53], **Fig. 4, Table 3**). Although majority of AEs showed stable DNA methylation levels across the age groups, AEs in C1 and C10 with decreasing activity signal were hypermethylated with age **(Fig. 4D)**. Consistent with this, the deactivated clusters also showed substantially lower TF footprinting signals than AEs in activated clusters **(Fig. 4E)**. In contrast, C2, C3, and C6 enhancers retained a substantial fraction of hypomethylated loci, resulting in a typical bimodal DNAm distribution. We observed stronger, albeit noisier, TF footprinting signals in age-activated clusters. For example, the age-activated C3 showed much stronger TF footprinting enrichment than the age-deactivated C1 (**Supplementary Fig. 9**). The AE clusters also showed distinct genomic positional preferences. AEs in deactivated clusters (C1 and C10) were located farther from the TSS compared to the activated clusters C2, C3, and C6 (∼14 kb on average compared to ∼4 kb, padj < 0.05; **Supplementary Fig. 10**). Other than the enhancer categories, the deactivated AE clusters overlapped most frequently with the *acetylation* state from the chromHMM-annotations, while the activated AE clusters overlap most with the *promoter* state (**Supplementary Fig. 11**). In summary, enhancers located far from transcriptional events show a weakened activity with age, reflected in their chromatin states and DNA methylation landscape.

### AP-1 TFBS enrichment in deactivated heart enhancers and closing chromatin

To identify transcription factors (TFs) that may bind within the AEs, we searched for enriched TF motifs across the heart-specific AE clusters (see Methods). Significant motif enrichments were detected in only two of the six analyzed clusters (BH-adjusted q <=0.05), particularly in C1 and C3 **(Fig. 4F)**. Enhancers in the age-deactivated C1 cluster (n=255) were enriched for motifs associated with nine bZIP TFs, including FOS, ATF3, FRA1, FRA2, BATF, JUNB, FOSL2, and JUN-AP1 (**Supplementary Fig. 12**). Notably, FOS, a member of the AP-1 family, was predicted to bind at 64 of 255 (∼26%) age-deactivated enhancers, compared to only ∼9% of genomic enhancers overall. In contrast, the age-activated C3 enhancers (n=344) showed exclusive enrichment for ETS-family TF motifs, including ELF5, ELF3, EHF, EGR, ETV2, and ETS1 (**Supplementary Fig. 12**). Interestingly, most of these enriched TFs also showed an age-associated increase in gene expression in human left-ventricular heart tissue. For example, *FOSL2* (r ∼0.9), *ATF3* (r ∼0.9), *ETS1*, (r ∼0.8) and *ELF3* (r ∼0.7) exhibited strong positive correlations between transcript abundance and age (**Supplementary Fig. 13**), irrespective of whether the clusters were activated or deactivated during aging.

To further scrutinize this finding, we asked whether age-associated chromatin changes are enriched for motifs of the same TF family. Following a methodology to identify differentially accessible regions (DARs) similar to [31], we examined TF motif enrichment in age-associated opening and closing DARs. We identified 12,917 opening and 11,302 closing DARs from chromatin accessibility profiles of young and old heart tissue (23 versus 71 years, n=4 per group; **Supplementary Fig. 14**). Despite no significant enrichment in the opening DARs, closing DARs were enriched for 137 TF motifs, including AP-1. This result is consistent with the motif enrichment observed in the C1 enhancer cluster (**Supplementary Fig. 15**). Lastly, when overlapping the chromatin accessibility signals with the AE clusters, we observed rather moderate changes, with reduced chromatin accessibility in older samples compared to young samples in clusters C2, C3, and C6 (71 versus 23 years, n=4; **Supplementary Fig. 16**).

### Regulatory function of heart aging enhancers in disease progression and during aging

Because enhancers modulate the expression of their target genes, we asked whether AEs in the heart can be linked to age-dependent changes in their targets’ expression. We linked 2358 AEs to their corresponding target genes using the heart-specific ENCODE-rE2G annotations [17], keeping only the heart expressed gene candidates (TPM >10, n=60, **Fig. 5A**). Across the AE-gene pairs, we observed a biologically irrelevant correlation between enhancer activity and their respective targets’ expression (Spearman’s r 95% CI: 0.00–0.17, N=65; **Fig. 5B, Table 6**). A similarly weak correlation was also observed for the set of non-AE enhancer-gene pairs (95% CI: 0.08–0.11, N=7840). We therefore focused on the analysis of individual AE-gene pairs. Among the pairs, five genes showed a strong positive correlation (r >0.6) between enhancer activity and corresponding expression: *LMOD3* (Leiomodin 3), *TXN2* (Thioredoxin 2), *EZH1* (Enhancer Of Zeste 1 Polycomb Repressive Complex 2 Subunit), *MAP2K2* (Mitogen-Activated Protein Kinase 2, **Fig. 5C**), and *CIZ1* (CDKN1A Interacting Zinc Finger Protein 1). In particular, *MAP2K2* was part of two such strongly correlated AE-gene pairs. The regulatory CRE on chr19:4,077,701– 4,078,400 showed a strong increase in both H3K4me1 and H3K27ac signal with age **(Fig. 5C)**. The second *MAP2K2* AE pair, as well as all other enhancers associated with the *LMOD3*, *TXN2*, *EZH1*, and *CIZ1* genes, exhibited a pronounced age-associated increase in activity, accompanied by an increase in corresponding gene expression (**Supplementary Fig. 17**).

**Figure 5:**
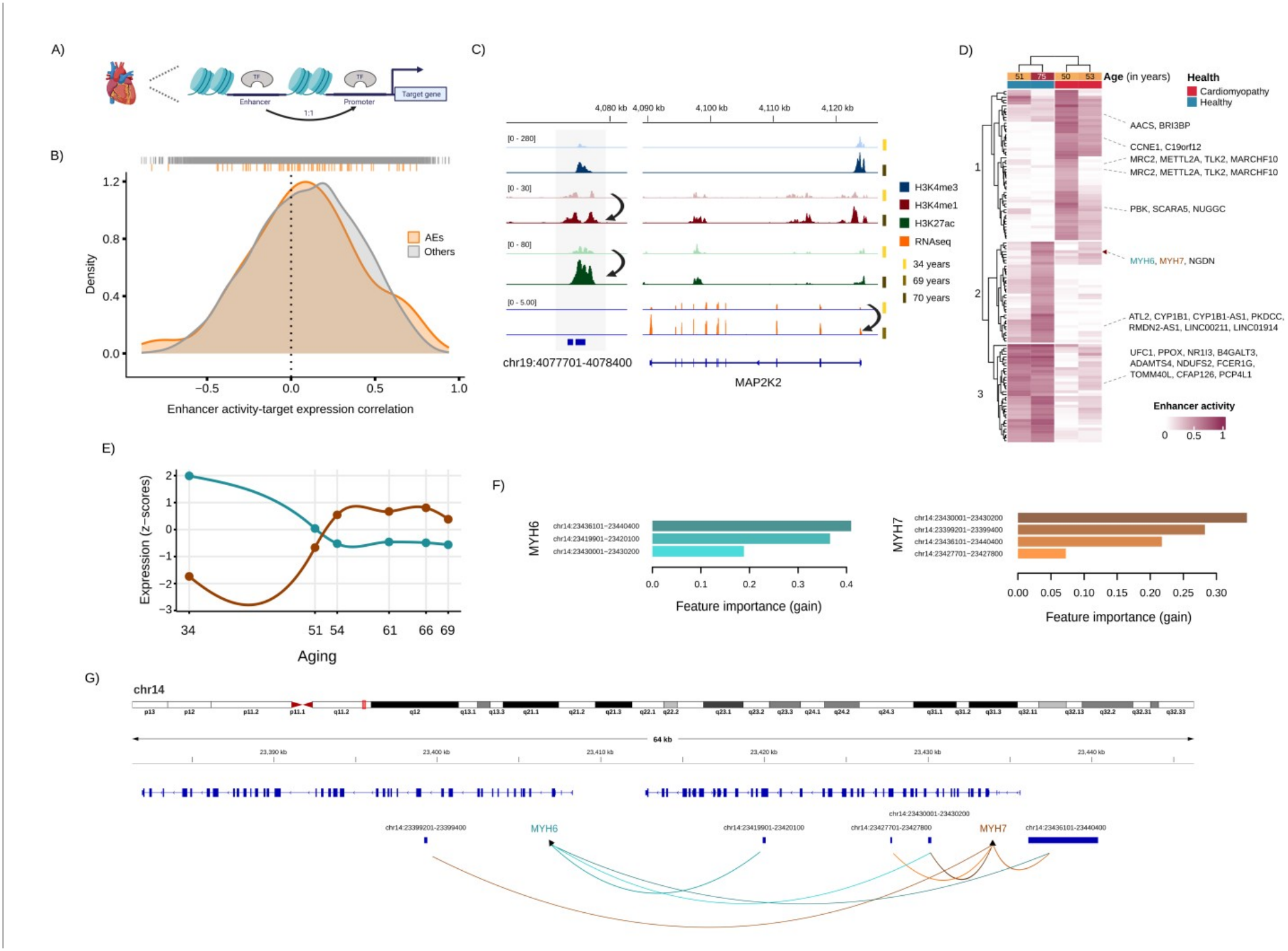
A) Schematic representation of gene associations for heart AE enhancers identified using ENCODE-rE2G. **B)** Density plot showing the correlation between target gene expression and enhancer activity for AE enhancers compared with all reference enhancers. Bar plots above the density curves indicate the relative distribution of observations along the correlation coefficient (x-axis). **C)** *MAP2K2* enhancer element, illustrating age-associated histone modification (HM) changes together with corresponding RNA-seq profiles **(Table 2)**. **D)** Heatmap showing enhancer activity in dilated cardiomyopathy and control samples (N=2 each), with age and pathology indicated as column annotations. Genes associated with corresponding enhancers from each cluster are displayed on the right. **E)** The line plot shows the mean expression change (z-scores on the y-axis) of *MYH6* and *MYH7* with age (x-axis in years). **F)** The bar plots show the importance of individual enhancers (x-axis) in expression-level gene models for *MYH6* (left) and *MYH7* (right). **G)** The genomic snapshot of the two myosin gene loci and their associated enhancers on chr14, with connections colored by strength of enhancer regulatory importance.

Given evidence that a subset of AEs may be linked to changes in gene expression, we next asked whether these enhancers are also affected in a pathological context and examined AE activity in dilated cardiomyopathy (DCM). To do so, we calculated the enhancer activities using CRUP-EP for two DCM and two healthy samples using histone modification data from [32]. Principal component analysis of AE activity revealed a clear separation of DCM samples from healthy controls, with PC1 explaining 57% of the variance (**Supplementary Fig. 18**). Hierarchical clustering of 2358 AEs’ activity (**Supplementary Fig. 19**) revealed three clusters with substantial differences between DCM and control samples (**Fig. 5D, Table 6**). In particular, deactivated AEs in the DCM condition characterize cluster 3. Cluster 2 showed overall diminished AE activity in the DCM samples; however, it showed an age-associated increase among the healthy controls. One particular enhancer from cluster 2 at chr14:23,419,901–23,420,100 also showed accelerated activation during aging and disease progression. Activity at this enhancer was 4.2-fold higher in DCM samples than in the age-matched control. In contrast, activity in older controls was 12-fold higher than in the young control sample (highlighted in Fig. **5D**). Remarkably, this CRE on chr14 is predicted to regulate myosin genes, including *MYH7* (myosin heavy chain 7), a well-established driver of cardiomyopathy [33].

In addition, several genes associated with DCM-activated enhancers in cluster 1 have previously been implicated in cardiac pathology (**Fig. 5D**). These include *MRC2* (mannose receptor C-type 2), which has been linked to cardiac extracellular matrix remodeling, fibrosis, and arrhythmia [34]; *TLK2* (Tousled-like kinase 2), which has been associated with DNA damage in cardiomyocytes [35]; and *CCNE1* (cyclin E1), which has been implicated in pathological reactivation of the cardiomyocyte cell cycle [36]. Conversely, cluster 3 showed reduced enhancer activity in DCM and included enhancers associated with genes linked to established features of cardiomyopathy, including *NDUFS2* (NADH ubiquinone oxidoreductase core subunit S2), which is implicated in mitochondrial dysfunction in DCM [37]; *ADAMTS4* (a disintegrin and metalloproteinase with thrombospondin motifs 4), which has been linked to cardiac fibrosis [38]; and *FCER1G* (Fc epsilon receptor Ig subunit gamma), which is associated with myocardial immune infiltration [39].

### Myosin expression switch with age could be enhancer-activity dependent

We further investigated the myosin locus on chr14 for enhancers. The ENCODE-rE2G annotation [17] linked a total of 12 nearby enhancer elements from our reference enhancer set to the two myosin genes (**Supplementary Fig. 20**). Specifically, 11 enhancers were linked to the *MYH6* gene (myosin heavy chain 6) and all 12 enhancers to *the MYH7* gene, with the chr14:23,425,101-23,425,300 enhancer element being specific to *MYH7*. *MYH6* encodes the α form of the myosin heavy chain, while *MYH7* encodes the β form in humans. Interestingly, *MYH7* expression showed a positive correlation with age (r ≈0.88, N=8; **Fig. 5E**), whereas *MYH6* was strongly negatively correlated with age (r ≈−0.90, N=8; **Fig. 5E**). Thus, the regulatory influence of multiple CREs on *MYH7* and *MYH6* indicates a more complex, potentially additive relationship.

To summarize this convoluted regulatory effect of multiple CREs, we trained gene-level models for *MYH6* and *MYH7* to predict gene expression based on the activities of all nearby enhancers. Interestingly, only 3 of 11 enhancer elements explained more than 90% of *MYH6* expression variance, whereas 4 enhancers explained 92% of *MYH7* expression variance **(Table 6)**. The predicted enhancer at chr14:23,436,101-23,440,400 bp (upstream of *MYH7* TSS) was the most important for predicting *MYH6* expression and, at the same time, among the top three contributors in the *MYH7* gene model **(Fig. 5F)**. Interestingly, Gacita et al. [40] showed for an adjacent genomic region (chr14:23,442,792-23,443,752) of this enhancer, that it has a strong association with myosin genes in human cardiomyocytes derived from induced pluripotent stem-cells (iPSC-CMs). A knockout (–/–) of this element in iPSC-CMs was shown to significantly shift the ratio of α-MYH/β-MYH at both the mRNA and protein levels, favoring the *MYH6* products [40]. This is consistent with what we observed during aging, when the enhancer loci upstream of *MYH7* promoter is activated, and *MYH7* expression increases alongside decreased *MYH6* expression. Taken together, we identified an enhancer region activated during aging that may drive the *MYH6*/*MYH7* expression switch in cardiac cells.

## Discussion

Enhancers are cis-regulatory elements that fine-tune gene expression and contribute to cell type-specific transcriptional programs. Despite their relevance, genome-wide identification and functional characterization of enhancers has remain challenging [41]. Conversely, histone-modification based annotation from CRUP showed consistent enhancer enrichment across chromatin-state annotation, binding of the associated coactivator EP300, and overlap with experimentally validated elements.

Contrary to transcriptomic-aging that has been associated with a partial loss of tissue and cellular identity [5][42], enhancer-aging showed a minimal loss-of-identity effect at the tissue-level. Further, despite pronounced tissue-specific differences in enhancer aging, we identified a small subset of enhancers that exhibited age-associated changes across multiple tissues. Interestingly, the most strongly activated AE was located in the *ZKSCAN3* gene body. ZKSCAN3 is associated with senescence safeguarding in human stem cells by stabilizing heterochromatin and the nuclear lamina [57]. Also, we observed that AE activity distinguished young and aged samples across heart, lung, and muscle. However, given the limited sample size, a multi-tissue aging clock model based on AE activity was limited for age-predictive performance. Interestingly, some of the consistently activated AEs in heart, lung, and muscle were enriched for TF motifs associated with developmental and differentiation programs, including ZEB2 (zinc finger E-box binding homeobox 2) and EGR (early growth response) (**Supplementary Fig. 21**). Notably, MEF2C (myocyte enhancer factor 2C) was the only TF motif enriched among deactivated enhancers across analyzed tissues. *MEF2C* is a key regulator of tissue homeostasis, suggesting that its age-associated enhancer regulation may reflect broader homeostatic changes across tissues [43][44].

In post-mitotic heart, many enhancers underwent activity transition during early life (between 3 and 34 years; C1, C3, and C6). In contrast, only a few changed after midlife (after 34 years; C10 and C2). This finding underscores temporal patterns in enhancer activity. Although more enhancers were activated during heart aging, the deactivated enhancers exhibited a greater magnitude of change. Also, activated enhancer activity shifted from a largely inactive state toward intermediate levels and became more spread. This might suggest a loosing of their regulatory control, a pattern consistent with age-associated epigenetic drift [45], which was not observed for the deactivated enhancers (C1 & C10). Notably, the deactivated enhancer clusters also consistently exhibited a hypermethylated state across the analyzed aging cohort, potentially indicating a more regulated mode of enhancer deactivation by DNA methylation.

Consequently, deactivated enhancers showed fewer TF binding events than their activated counterparts and were more distant from TSSs. This may suggest that distal enhancers are more susceptible to age-associated deactivation, potentially due to reduced exposure to transcriptional activity. Surprisingly, the largest cluster of deactivated AEs (C1) was enriched for AP-1 motifs, despite the well-established role of AP-1 family members as pioneer factors. Our investigation also revealed that AP-1 family motifs were enriched among heart-specific DARs that become less accessible with age. This observation is difficult to reconcile with a previously proposed model in which increased AP-1 activity contributes to age-associated chromatin opening and TF-binding redistribution [31][46]. Instead, our findings suggest that the AP-1-dependent aging program may be less generalizable and does not apply to the post-mitotic human heart. Given recent reports on a pioneer role for *ETV2* (ETS variant transcription factor 2) [47], our data also call for a deeper investigation of the ETS family in cardiac tissue. Clearly, motif-based investigations alone are insufficient, and understanding these observations will require a thorough profiling of TFs binding at AEs across aging.

In the human heart, most AE target genes were weakly correlated with enhancer activity, likely reflecting limitations in the CRE-to-target annotations, or weak activity changes in AEs particularly in the aging heart. Nevertheless, we identified at least six AE-gene pairs with strong activity correlations to their target gene expression. For these plausible enhancer-regulated aging expression changes, at least four out of the five genes had cardiac relevance. For instance, *LMOD3* regulates actin thin-filament organization in striated muscle and is associated with myopathies [55]. Its increased expression in the aging heart may be associated with actin nucleation, although the functional consequences remain unclear given the importance of sarcomeric protein stoichiometry for contractile integrity [56]. The age-associated upregulation of *EZH1*, a catalytic member of the Polycomb Repressive Complex 2 (PRC2), is also interesting, as it contributes to murine cardiac development and regeneration [58][59]. *TXN2* maintains mitochondrial redox homeostasis and protects cardiac mitochondria against oxidative stress [60]. *MAP2K2* on the other hand, a component of the MAPK signaling cascade, is implicated in cardio-facio-cutaneous syndrome and other RASopathies associated with cardiac defects [48][49]. Additionally, a subset of AEs showed contrasting activity in dilated cardiomyopathy (DCM) samples compared to the healthy controls, suggesting potential disease relevance. The enhancers were also associated with genes involved in cardiac contractility and remodeling, including the cardiomyopathy-associated genes *MYH6* and *MYH7* [33], as well as *NDUFS2* and *ADAMTS4*, suggesting a coordinated enhancer-mediated regulation of sarcomeric, mitochondrial, and extracellular matrix pathways during cardiac disease progression.

Further, multiple enhancer elements may regulate age-dependent changes in the expression of the two myosin genes in the human left ventricle, consistent with previous observations in rats [50]. MYH6 (α-myosin) differs functionally from MYH7 (β-myosin). MYH6 exhibits faster ATPase activity and more rapid, forceful contraction, whereas MYH7 supports slower, more energetically efficient contraction [51][52]. While this myosin expression switch may contribute to declining cardiac performance with aging, age-activated enhancer elements such as chr14:23,436,101-23,440,400 may drive this regulatory switch. However, the molecular mechanisms underlying age-dependent changes in these CREs remain to be determined.

In the future, integrating chromatin accessibility, DNAm, and TF-binding regulatory profiles will be necessary to disentangle better the causes and consequences of age-associated changes in enhancer activity. A major limitation of the present study is the scarcity of healthy human samples with histone modification data suitable for enhancer analysis. Even in the largest heart sub-cohort (n=28), no samples were available between 3 and 34 years of age, a period during which substantial remodeling of the regulatory landscape may occur. Future studies based on larger, age-distributed, multi-tissue cohorts with matched multi-omics measurements will be essential to resolve the complex interplay among CREs and their contribution to gene expression changes during biological aging.

## Methods

### Histone-modification dataset

We retrieved ENCODE- or Roadmap-generated single-end ChIP-seq profiles from 166 human tissue samples for the histone marks (HMs) H3K4me1, H3K4me3, H3K27ac, and Input control, processed under unique BioSample accession IDs **(Table 1)**. The HM ChIP-seq experiments (including Input controls) had an average of 42.8 million mapped reads (min ∼1.7M, max ∼266M; 95% CI: 40.9M to 44.8M) and were downloaded as BAM files between 18 and 21 September 2023 from the ENCODE portal (www.encodeproject.org) [54]. BAM files were generated by the ENCODE3/4 pipeline using the hg38 reference genome. Input and HM data selection was controlled by identical biosample and healthy status without additional treatment.

### Expression, chromatin, and DNAm heart datasets

Additional datasets **(Table 3, 4)** were also downloaded from ENCODE in processed form: 24 samples of total RNA-seq across 13 age time points; 38 ATAC-seq samples of 19 time points ranging from 41 to 73 years, including 8 single-nucleus snATAC-seq derived datasets; 6 DNA methylation (WGBS) samples from four time points.

### Enhancer prediction

We used the Condition-specific Regulatory Units Prediction (CRUP) v1.0.0 getEnhancers() function in R v4.4.0 to predict genome-wide enhancer activity at 100 bp bin resolution on the hg38 reference genome. This was done on the normalized matrices generated by the CRUP v1.0.0 normalize() function using the default settings.

### Reference enhancer set

The enhancer reference set was compiled from 1,360,512 bins with a CRUP enhancer score of >0.9 (scale range 0 to 1) in any of the 166 ChIP-seq samples. Neighboring bins were merged into 358,003 regions using the GenomicRanges v1.56.2 reduce() function while collapsing enhancer activity into means and subsequently filtered for overlap with the cPeaks annotation of open chromatin regions [27], resulting in 199,496 enhancer regions.

### Enhancer-feature enrichments

Signals of EP300 (N=250 ChIP-seq profiles downloaded from ENCODE), FANTOM5 and TSS (Ensembl GRCh38) tracks were quantified over predicted enhancer and non-enhancer regions using deepTools computeMatrix v3.5.5 with 5 kb upstream and downstream flanks, a bin size of 100 bp and missing data set to zero. Average signal profiles were visualized using deepTools plotProfile v3.5.5, displaying mean signal intensity across scaled regions for enhancers and non-enhancers. Predicted enhancer regions were intersected with ChromHMM annotations using the findOverlaps() function in R, and the frequency of overlapping chromatin states was quantified and expressed as percentages to characterize their epigenomic context.

### Age differential (AE) enhancer analysis

The cohort (N = 166) was pre-filtered to exclude tissues whose samples were insufficiently distributed across the age range, resulting in a final cohort of N = 129 samples for differential analysis. Age-associated differences in enhancer activity were assessed using linear modeling with the limma package v3.60.6. For each enhancer, we fitted a linear model with age as a continuous variable and tissue as a categorical covariate to account for tissue-specific effects. The model can be expressed as:

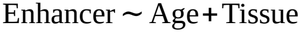

We fitted the model using ordinary least squares, followed by empirical Bayes moderation of standard errors, and assessed statistical significance of age-associated effects using the moderated t-statistics; P-values were adjusted for multiple testing using the Benjamini–Hochberg false discovery rate procedure.

### Enhancer aging-clock

We trained a classical chronological age predictor model, from the enhancer activity using regularized linear regression. Feature selection was performed using the AE enhancers subset as features (n=2358). The cohort was split into a training set (N=129) consisting of samples used in the differential analysis, and the test set of all the excluded tissue samples (N=37). Chronological age was log-transformed prior to modeling, and tissue identity was encoded as a numeric covariate. Finally, a penalized Gaussian regression model was trained using elastic-net regularization as implemented in glmnet v4.1.9 in R, with mixing parameters alpha = 0.1 and 30-fold cross-validation to select the optimal regularization strength. The model can be expressed as:

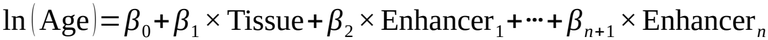

We evaluated model performance on the held-out tissue set samples (N=37) by computing absolute prediction errors for each sample, then summarizing and comparing them across tissues.

### Enhancer-based age prediction with cross-validation

To further test the aging clock-like behavior in a typical cross-validation setting, we implemented a feature selection and engineering architecture similar to our previous DNAm based aging-clock [30]. Chronological age prediction was performed in 10-fold cross-validation on 129 samples, defined using createDataPartition v7.0.1 {caret}. Within each training fold, enhancers were first ranked by their Spearmans’ age correlations–calculated from cor() {stats} v4.4.0, and the top 2% absolutely correlated enhancers were retained. To further reduce dimensionality and to account for multicollinearity, the selected enhancers were clustered into 1000 clusters using k-means clustering v4.4.0 {stats}, and cluster-level activity was summarized by the median signal. Tissue identity encoded as a numeric covariate, was regressed as an additional predictor. As described before, an elastic-net regression with a Gaussian error model was fitted to log-transformed age values using glmnet (alpha = 0.1), with the regularization parameter selected by internal cross-validation (CV), and errors were calculated after predicting on the remaining test-split (N ∼13 samples each CV fold).

### TF motif enrichment and footprinting in enhancers

Motif enrichment analysis was performed using HOMER (findMotifsGenome.pl) at default parameterization in hg38 genome. All enhancers (N=199,496) were used as the background set.

ATAC-seq footprinting scores were generated using TOBIAS v0.17.3 [53] and summarized across enhancer regions using deepTools computeMatrix scale-regions, with 3 kb flanking regions, and bin size of 100. Mean footprinting scores were visualized using plotProfile with profiles calculated independently for each enhancer cluster.

### Clustering of heart AEs

AEs activity in heart tissue samples was clustered by median enhancer activity over age-groups using clust v1.18.0 in five sequential iterations.

### Myosin genes expression prediction via enhancer activity

Enhancer activity was used to predict expression of *MYH6* and *MYH7* genes using the gradient boosting regression algorithm implemented with XGBoost v1.7.11.1 in R. Enhancers linked to each gene were extracted from the differential enhancer dataset and used as predictor variables, while normalized RNA-seq expression values served as responses. Models were trained with the “reg:squarederror” objective for 100 boosting rounds. Feature importance scores were calculated using xgb.importance() and visualized with xgb.plot.importance() function.

### Visualization

Plots were created using R packages ggplot2 v3.5.1, ggridges v0.5.6 and ComplexHeatmap v2.20.0 as well as deepTools v3.5.5 plotHeatmap and plotProfile.

### Data availability

This research did not generate any new data. All datasets are freely available from public databases. The code for the entire analysis is deposited at https://github.com/Tusharpatel-lab/Enhancer-aging.

## Supplementary text

### AEs across heart, muscle, and lungs

For PCA based on AE activity, investigations on PC1 loadings (magnitude and direction) across the three most abundant tissues in the cohort identified 381 AEs (∼15%) that were consistently deactivated with age and 679 (∼29%) that were activated with age in heart, lung, and muscle **(Supplementary Figs. 6–7)**. Next, we examined the top 20% contributing AEs to PC1 loading in these three tissues respectively **(Supplementary Fig. 21)**. Here, among the top contributors, 140 enhancers were shared among the tissues, where most of them (∼76%) were concordantly activated or deactivated across the three tissues. However, 29 enhancers showed a strong positive loading in heart and muscles (∼21%), i.e., activate during aging, but got deactivated in the lung. This may indicate a shared sarcomere-based functional identity between muscle and heart tissues, which is uncommon in the lungs.

Further, because enhancers can act as transcription factor (TF) binding hubs, we also performed a TF motif enrichment analysis on these 140 common top PC1 contributor dysregulated AEs. Among the 126 AEs that show activation, we noted a motif enrichment for *ZEB2*, *EGR*, *HOXA10*, and *HAND2* (p-adj <=0.05). On the other hand, the *MEF2C* motif was enriched in 14 deactivated enhancers **(Supplementary Fig. 21)**. For the downstream target-genes (via ENCODE-rE2G annotations) of these common dysregulated AEs, a Gene Ontology (GO) analysis indicated impact on *integrin binding* signatures (padj <0.05) **(Supplementary Fig. 21)**. Specifically, the *VWF*, *CD9*, and *FBLN5* genes in the enriched *integrin* term were linked to activated conserved AE enhancers on chr12 (effect-size of 0.003) and 14 (effect-size of 0.006). The enhancer element for *VWF* and *CD9* on chr12:6,219,301-6,237,900 bp was recorded to gain activity across tissue systems in humans, such as circulatory, digestive, and nervous, during aging **(Fig. 3E)**.

## Supplementary figures

**Supplementary: 1).**
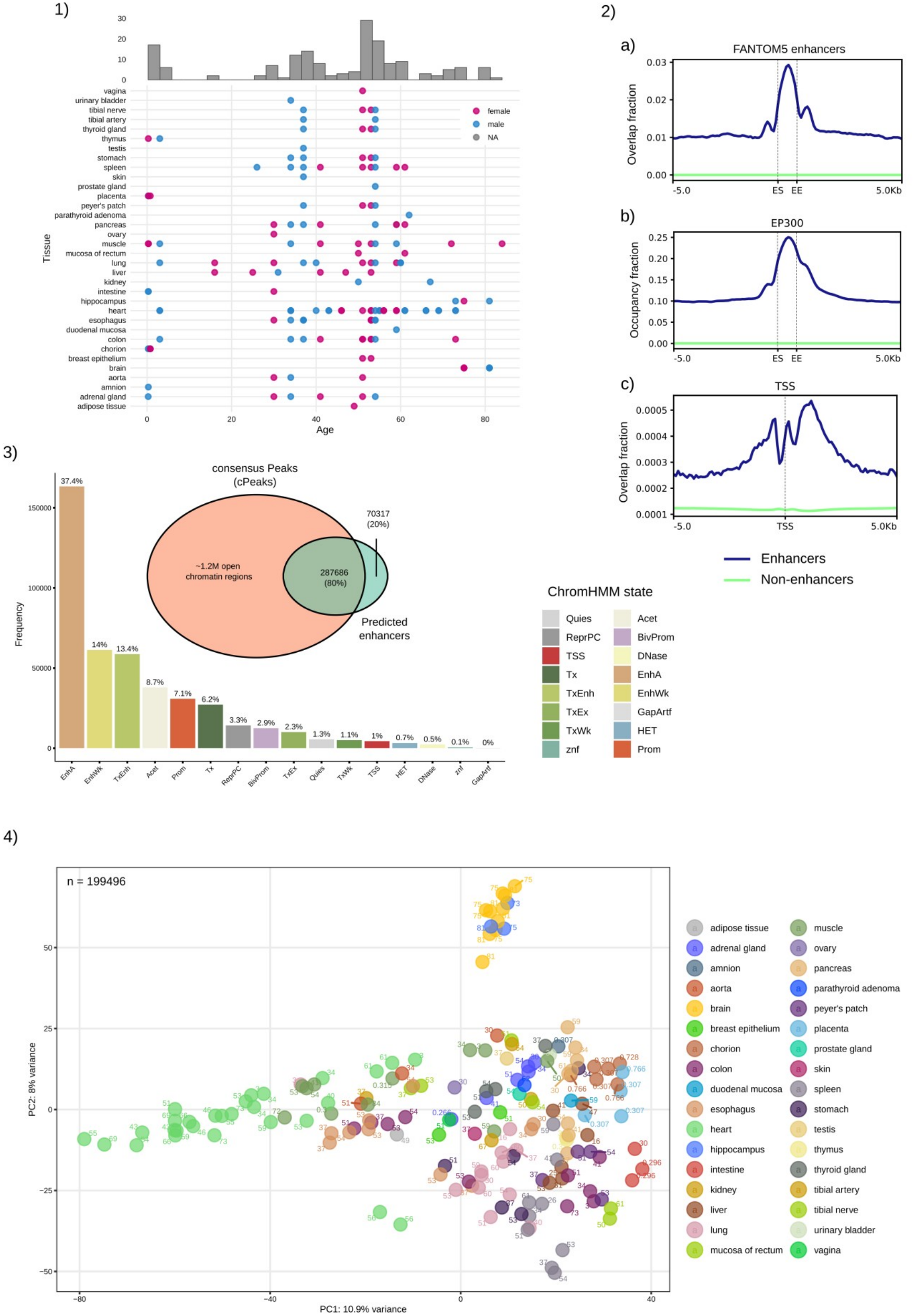
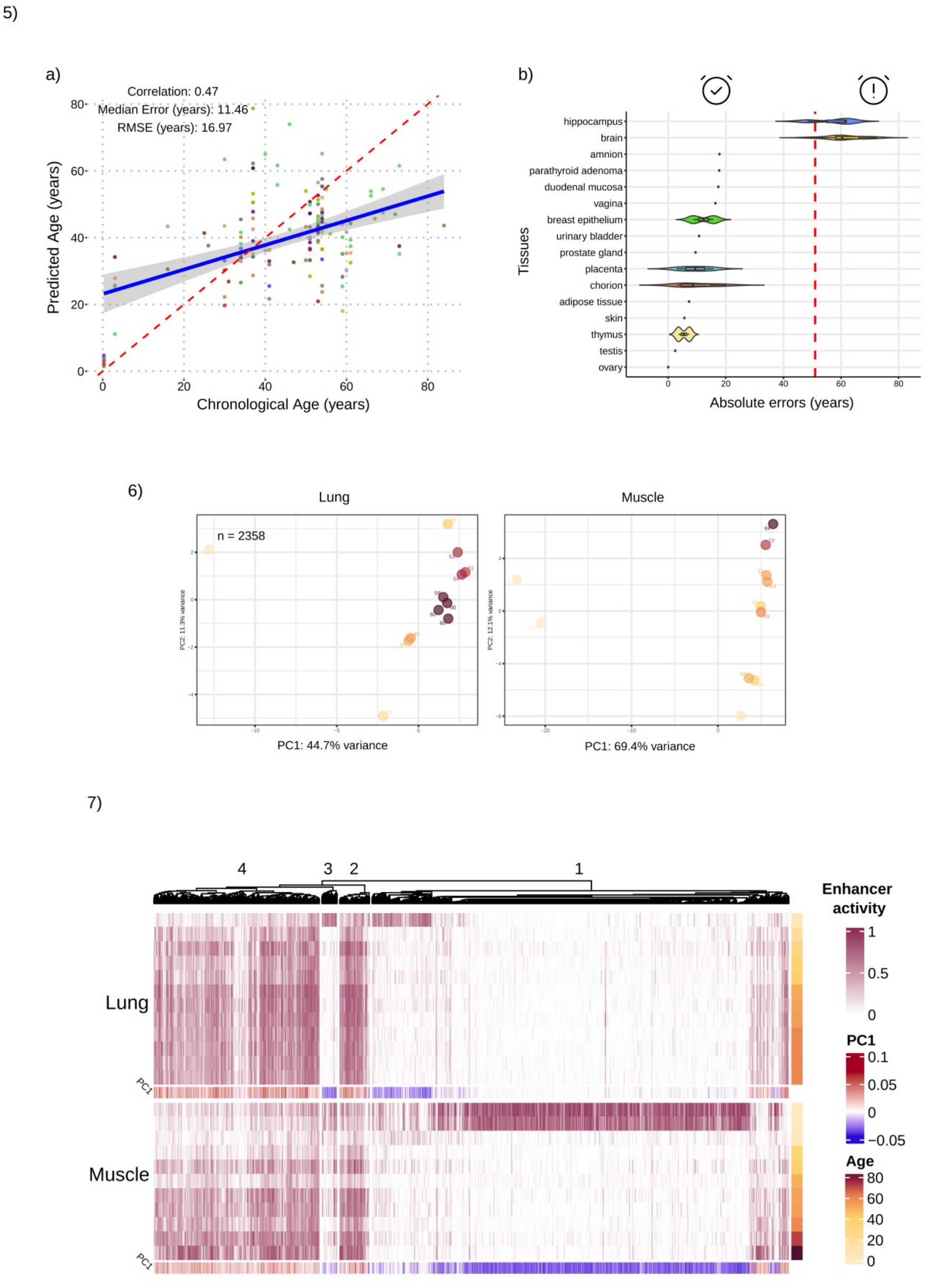
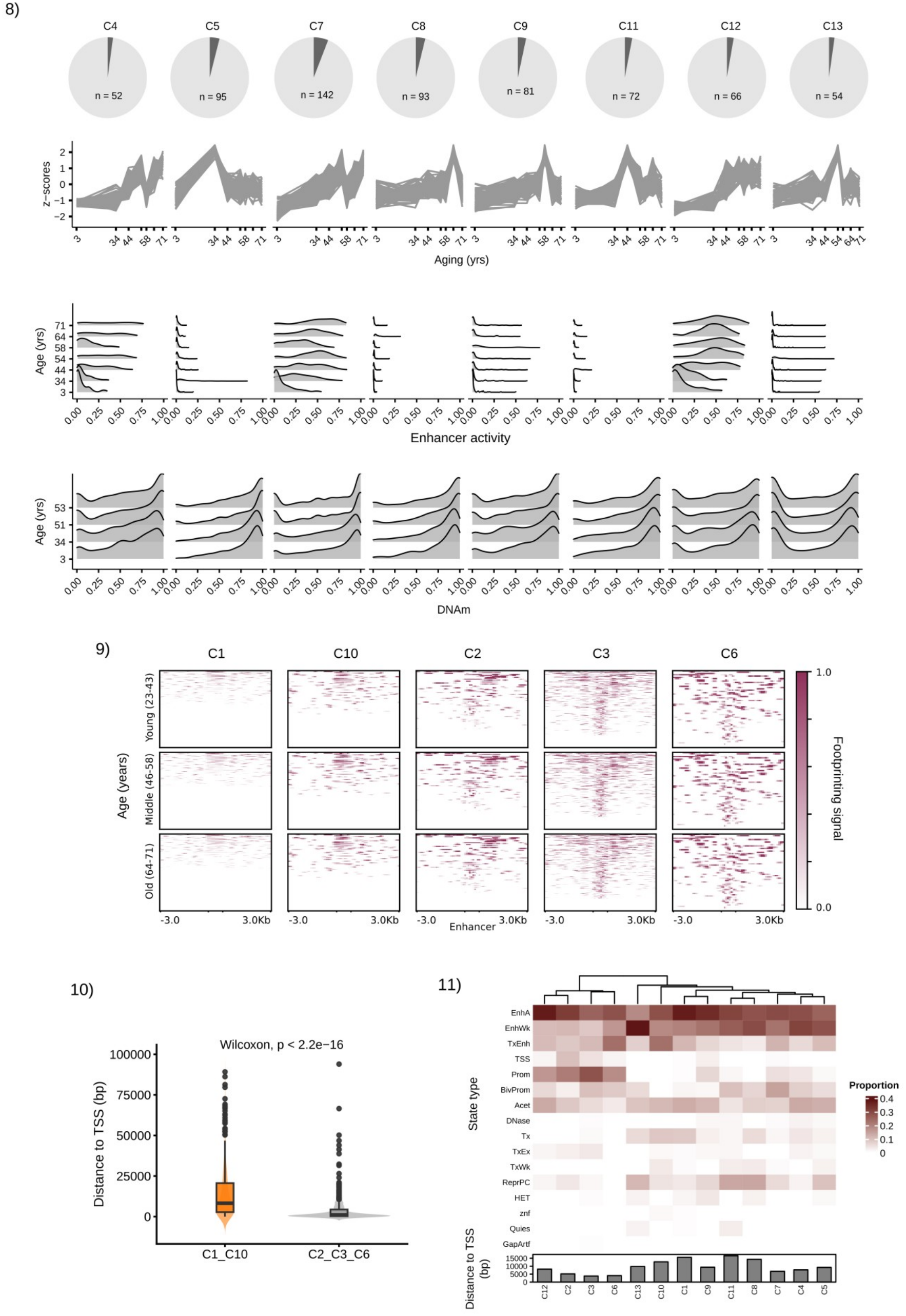
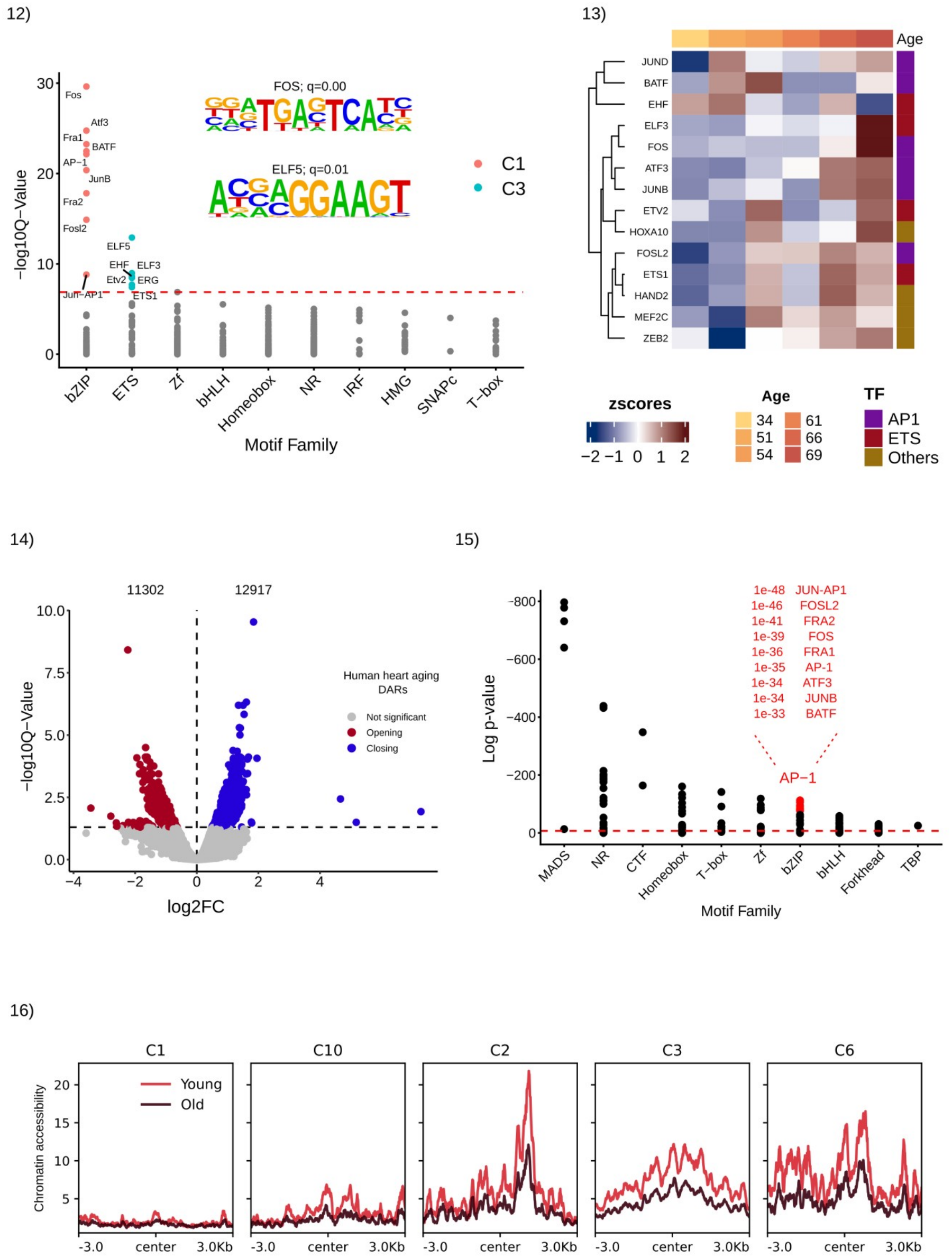
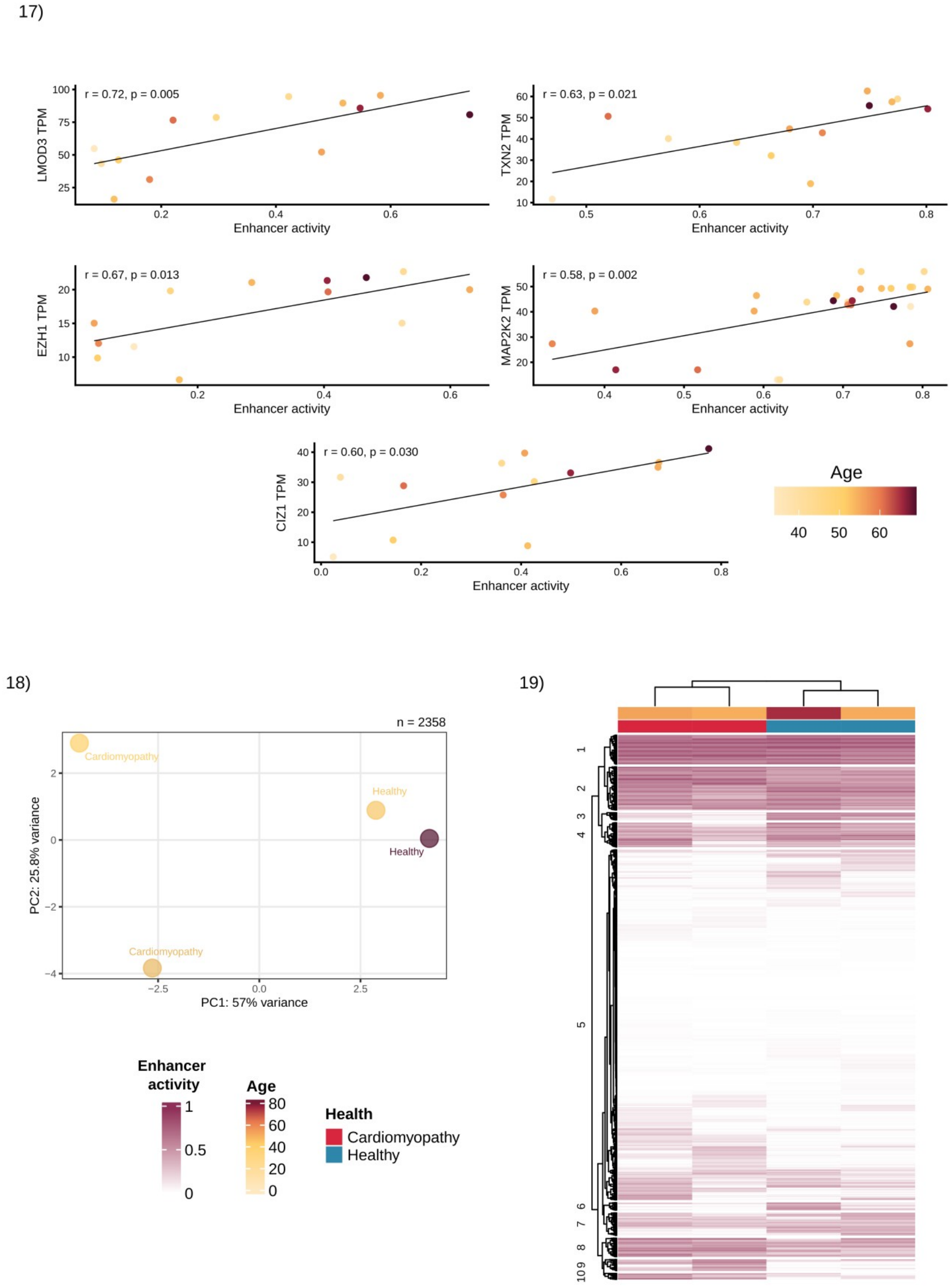
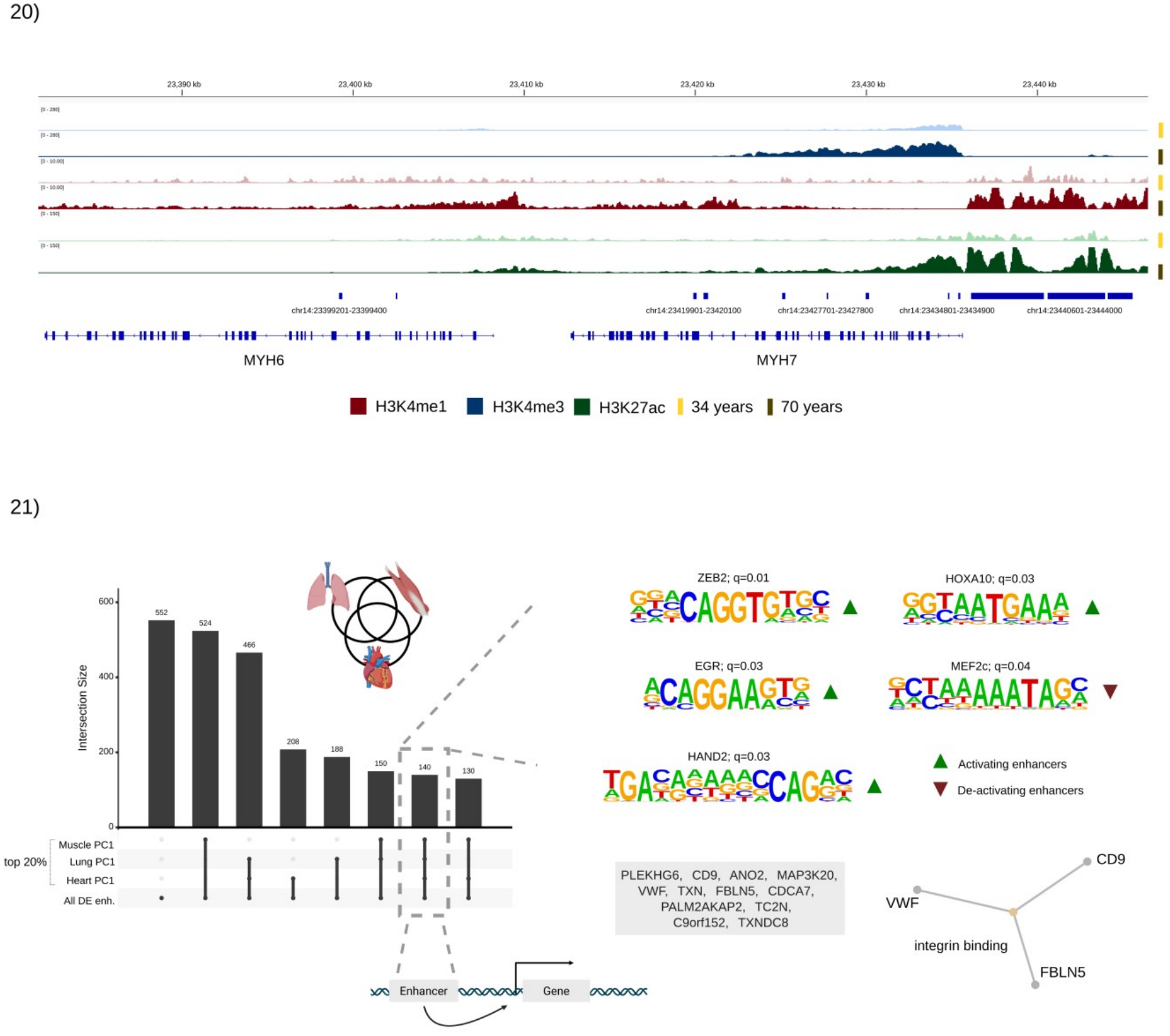
The cohort distribution (N=166). Plot shows age-distributed samples (x-axis) from tissues (y-axis). The histogram on the top represents number of samples for each unique age group. **2)** Profile plots of reference enhancers versus other genomic regions: **a)** activity of FANTOM5 enhancer annotation, **b)** EP300 occupancy from Cistrome derived ChIP-seq data, **c)** relative location to Ensembl GRCh38 TSS. **3)** Category wise plot showing overlap of reference enhancer regions with ChromHMM annotations. Venn-diagram from intersecting reference enhancer regions with open chromatin annotations (cPeaks). **4)** PCA analysis of all samples (N=166) against all reference enhancers (∼200k) colored by tissue identity. **5) a)** Age-prediction performance of the enhancer-based aging clock across unseen tissue samples (y-axis), shown as absolute prediction errors on the x-axis. The red line denotes the performance of a random predictor estimating the cohort mean age. **b)** The 10-fold cross-validation aging-clock scatter plot for the subset of samples demonstrating actual age on the x-axis and the enhancer clock model predicted age on the y-axis. **6)** The PCA plots from the most abundant tissue groups in the cohort, colored by age in years. **7)** The heatmap demonstrating the enhancer activity for all the AEs across most abundant tissue groups, along with their PC1 loading. **8**) The remaining enhancer clusters from the heart AE multi-omic analysis. The layers show: the fraction of enhancers in the respective cluster, the Z-scores, mean enhancer activity, and the DNAm levels. **9)** The heatmap for the footprint intensity in the selected heart enhancer clusters, and the 3kb region around them. **10)** Comparison of genomic distances (in bp on y-axis) of the enhancer summit to TSS for the three age-activated heart enhancer clusters, and the two deactivated enhancer clusters. **11)** The heatmap depicts the fraction of chromHMM based enhancer annotations in heart AEs. The bar plot on the bottom shows the average distance from the enhancer summit to the nearest TSS for respective cluster. **12)** Scatter plot for q-values of enriched TF family motifs and colored by heart enhancer clusters C1 and C3. The dotted red line denotes the statistical significance mark (q <0.05). Top: The two most significant TF consensus motif. **13)** Z-score transformed, TPM normalized gene-expression of TFs in heart over age (N=8). **14)** The volcano plot showing DARs plotted for their q-values and fold-changes across aging. Only the significant regions (points) are colored according to the legend annotation as opening or closing or NA. **15)** q-values from enrichment analysis for TF family motifs in closing DARs. Dotted red line denotes statistical significance at 0.05. Highlighted are motifs of AP-1 family members. **16)** The ATAC-seq profiles of heart samples over two aging groups (23 years versus 71 years, N=3 each), for the selected enhancer clusters. **17)** The different loci dot plot shows the respective enhancer activity on x-axis and the corresponding gene expression (in TPM) on y-axis, colored for the sample ages (in years) along with a regression line. **18)** PCA plot for DCM and control samples, based on activity of the AE enhancers. **19)** Heatmap of AE enhancers from the control and DCM samples, clustered into 10 groups. **20)** Genomic snapshot shows age-associated HM changes linked to MYH6/7 loci, along with all putative enhancer region annotation. **21)** UpSet plot depicts the intersection and set sizes of top 10% absolute PC1 loadings across tissue-specific PCA analyses from enhancer activity obtained from tissue-specific PCA analyses. Transcription factor motifs enriched (q-value < 0.05) within the common intersecting enhancer set identified. Arrows indicate the direction of enhancer activity change with age for activated or deactivated enhancers. Gene associations for the shared (heart, lungs, and muscles) AE enhancers were identified using ENCODE-rE2G, followed by GO enrichment analysis using clusterProfiler.

