## Supplementary figures and images for "Age-associated enhancer dynamics and their impact on cardiac gene regulation"

### Supplementary Fig. 1, Supplementary Fig. 2, Supplementary Fig. 3, Supplementary Fig. 4

1)

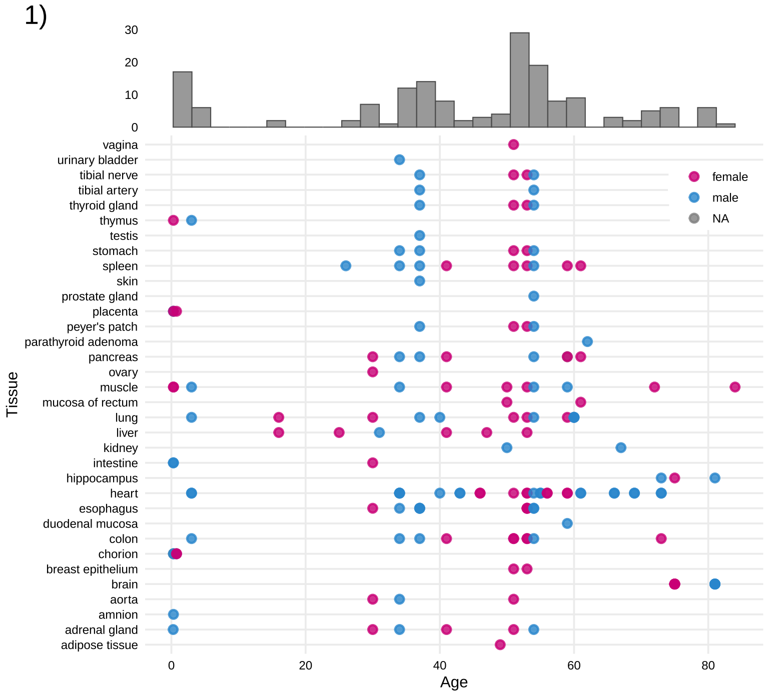

30
20
10
0
Tissue
vagina
urinary bladder
tibial nerve
tibial artery
thyroid gland
thymus
testis
stomach
spleen
skin
prostate gland
placenta
peyer's patch
parathyroid adenoma
pancreas
ovary
muscle
mucosa of rectum
lung
liver
kidney
intestine
hippocampus
heart
esophagus
duodenal mucosa
colon
chorion
breast epithelium
brain
aorta
amnion
adrenal gland
adipose tissue
0 20 40 60 80
Age
female
male
NA


2)

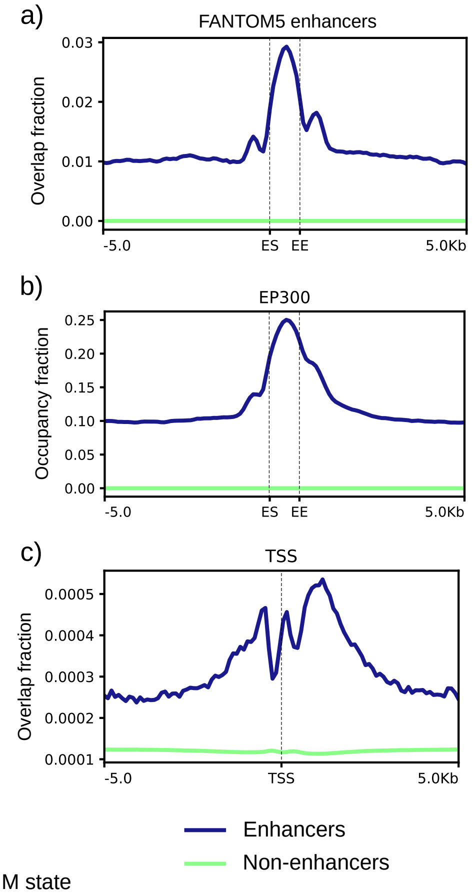

a)
FANTOM5 enhancers
Overlap fraction
0.03
0.02
0.01
0.00
-5.0 ES EE 5.0Kb
b)
EP300
Occupancy fraction
0.25
0.20
0.15
0.10
0.05
0.00
-5.0 ES EE 5.0Kb
c)
TSS
Overlap fraction
0.0005
0.0004
0.0003
0.0002
0.0001
-5.0 TSS 5.0Kb
Enhancers
Non-enhancers


3)

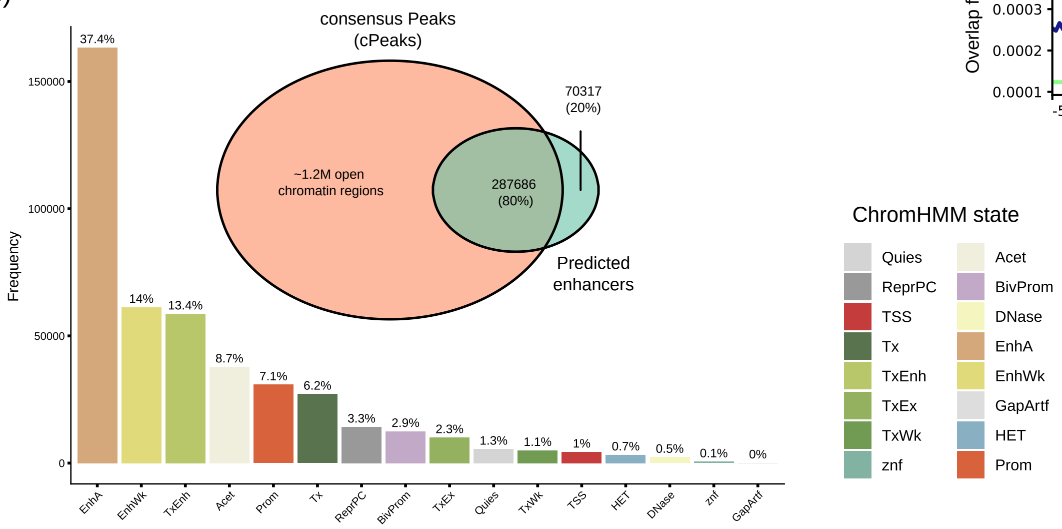

Frequency
150000
100000
50000
0
37.4%
14%
13.4%
8.7%
7.1%
6.2%
3.3%
2.9%
2.3%
1.3%
1.1%
1%
0.7%
0.5%
0.1%
0%
EnhA
EnhWk
TxEnh
Acet
Prom
Tx
ReprPC
BivProm
TxEx
Quies
TxWk
TSS
HET
DNase
znf
GapArtf
consensus Peaks
(cPeaks)
~1.2M open
chromatin regions
287686
(80%)
70317
(20%)
Predicted
enhancers
ChromHMM state
Quies
ReprPC
TSS
Tx
TxEnh
TxEx
TxWk
znf
Acet
BivProm
DNase
EnhA
EnhWk
GapArtf
HET
Prom


4)

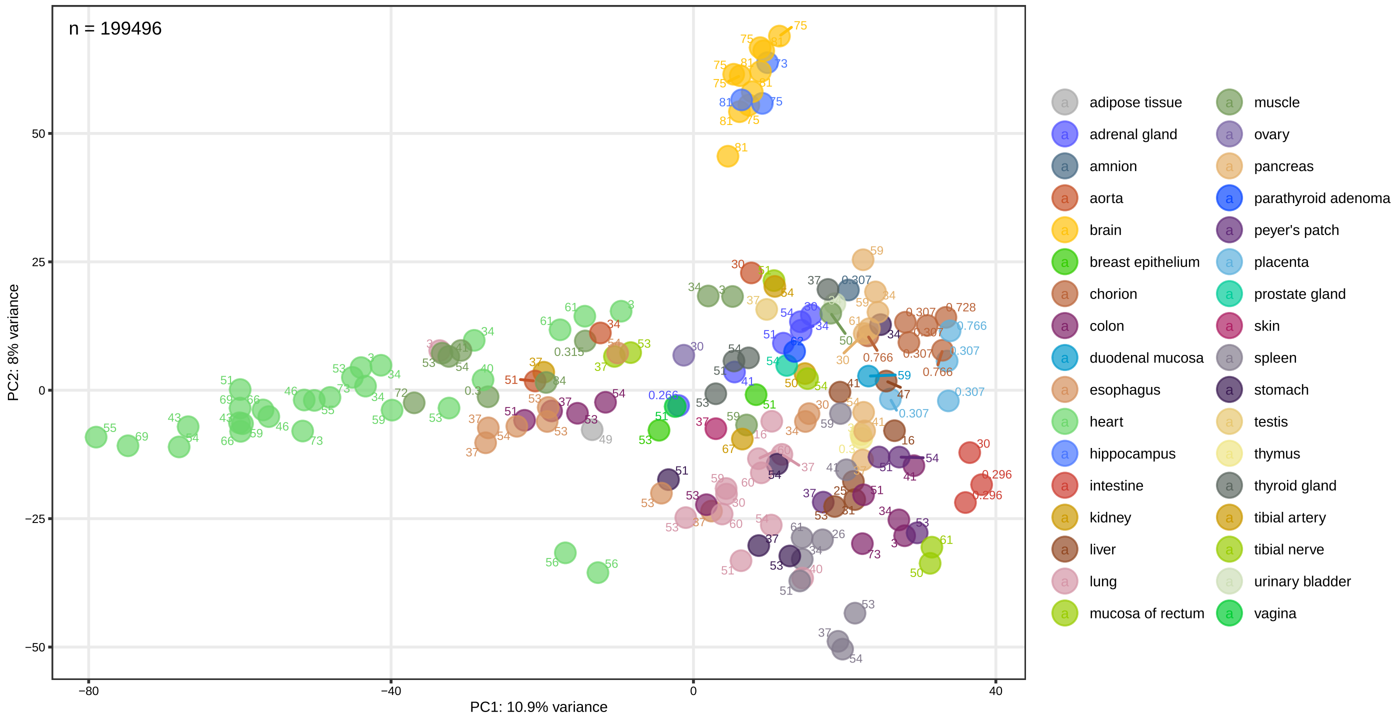

n = 199496
PC2: 8% variance
50
25
0
−25
−50
−80 −40 0 40
PC1: 10.9% variance
75
75
81
73
75
81
75
81
81
75
81
75
81
55
69
43
54
51
69
66
43
59
66
46
46
55
73
73
53
3
34
34
59
72
53
3
53
41
54
34
40
0.3
61
61
3
34
0.315
54
53
37
37
51
84
53
37
51
37
54
37
53
53
54
49
56
56
30
0.266
51
53
51
53
30
51
54
34
3
37
54
51
41
53
51
54
30
34
51
62
54
50
54
37
59
67
16
60
37
54
60
59
30
53
53
37
60
54
37
51
53
61
26
34
40
51
53
37
54
59
37
0.307
34
50
34
59
61
34
30
0.766
0.307
0.307
0.307
0.728
0.766
0.307
0.766
59
47
0.307
0.307
41
59
30
34
54
41
3
0.3
16
41
37
51
54
41
37
25
53
31
51
34
3
53
73
61
50
30
0.296
0.296
adipose tissue
adrenal gland
amnion
aorta
brain
breast epithelium
chorion
colon
duodenal mucosa
esophagus
heart
hippocampus
intestine
kidney
liver
lung
mucosa of rectum
muscle
ovary
pancreas
parathyroid adenoma
peyer's patch
placenta
prostate gland
skin
spleen
stomach
testis
thymus
thyroid gland
tibial artery
tibial nerve
urinary bladder
vagina

### Supplementary Fig. 5, Supplementary Fig. 6, Supplementary Fig. 7

5)

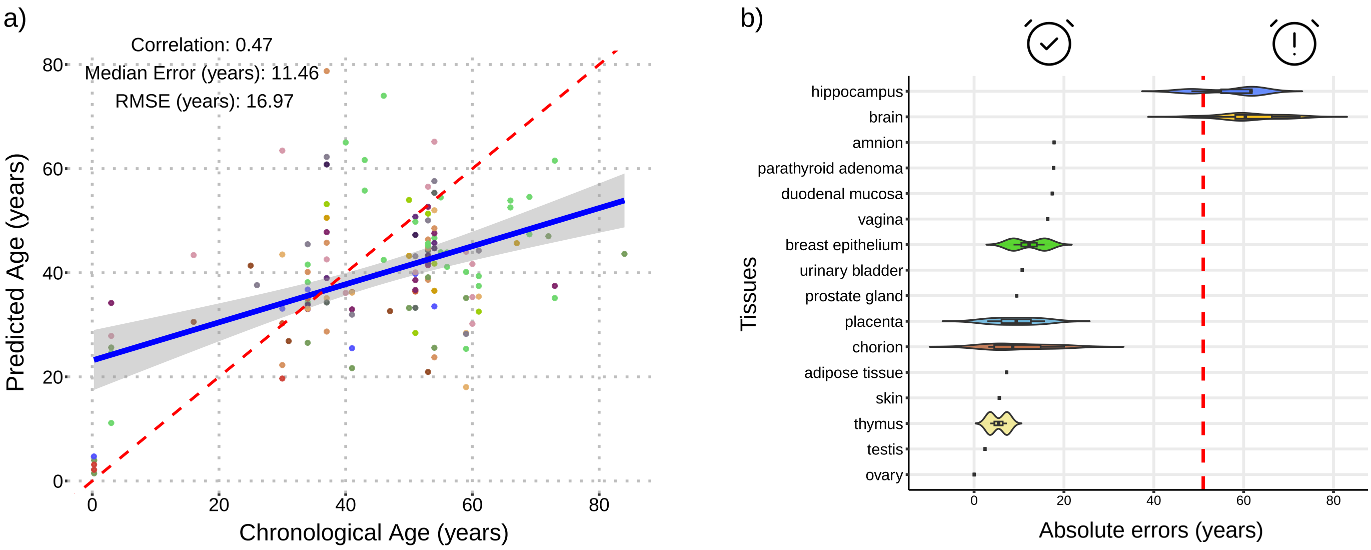

a)
Correlation: 0.47
Median Error (years): 11.46
RMSE (years): 16.97
Predicted Age (years)
80
60
40
20
0
0 20 40 60 80
Chronological Age (years)
b)
Tissues
hippocampus
brain
amnion
parathyroid adenoma
duodenal mucosa
vagina
breast epithelium
urinary bladder
prostate gland
placenta
chorion
adipose tissue
skin
thymus
testis
ovary
0 20 40 60 80
Absolute errors (years)


6)

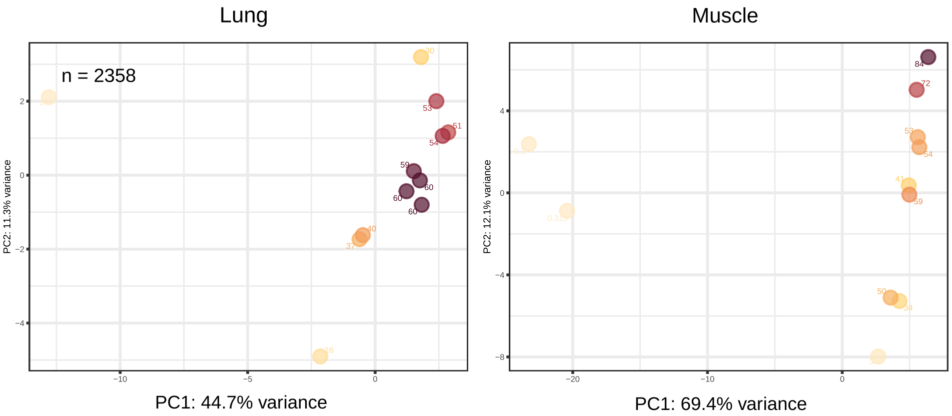

Lung
n = 2358
PC2: 11.3% variance
2
0
−2
−4
30
53
51
54
59
60
60
60
40
37
16
−10 −5 0
PC1: 44.7% variance
Muscle
PC2: 12.1% variance
4
0
−4
−8
84
72
53
54
41
59
0.315
50
34
3
−20 −10 0
PC1: 69.4% variance


7)

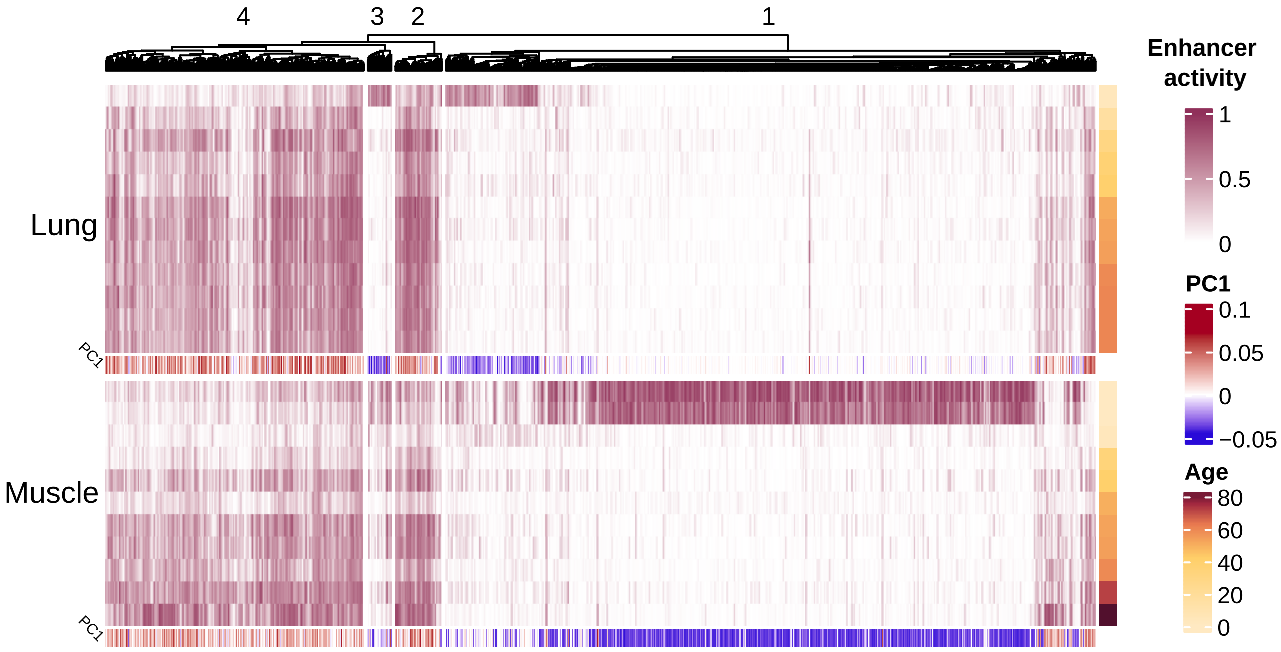

4
3
2
1
Lung
PC1
Muscle
PC1
Enhancer activity
1
0.5
0
PC1
0.1
0.05
0
−0.05
Age
80
60
40
20
0

### Supplementary Fig. 8, Supplementary Fig. 9, Supplementary Fig. 10, Supplementary Fig. 11

8)

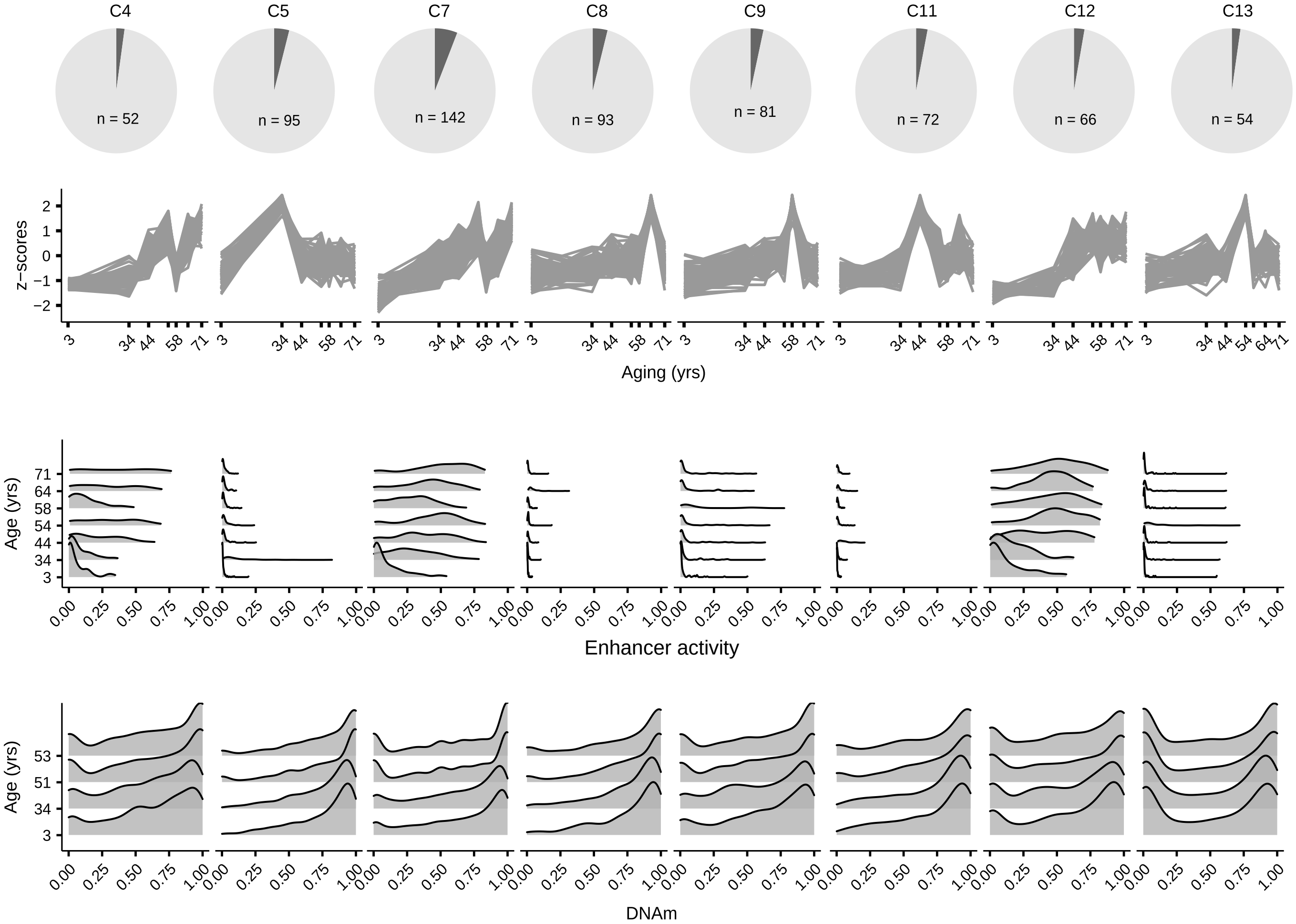


C4
C5
C7
C8
C9
C11
C12
C13
n = 52
n = 95
n = 142
n = 93
n = 81
n = 72
n = 66
n = 54
z−scores
2
1
0
−1
−2
3 34 44 58 71
3 34 44 58 71
3 34 44 58 71
3 34 44 58 71
3 34 44 58 71
3 34 44 58 71
3 34 44 58 71
3 34 44 54 64 71
Aging (yrs)
Age (yrs)
71
64
58
54
44
34
3
0.00 0.25 0.50 0.75 1.00
0.00 0.25 0.50 0.75 1.00
0.00 0.25 0.50 0.75 1.00
0.00 0.25 0.50 0.75 1.00
0.00 0.25 0.50 0.75 1.00
0.00 0.25 0.50 0.75 1.00
0.00 0.25 0.50 0.75 1.00
0.00 0.25 0.50 0.75 1.00
Enhancer activity
Age (yrs)
53
51
34
3
0.00 0.25 0.50 0.75 1.00
0.00 0.25 0.50 0.75 1.00
0.00 0.25 0.50 0.75 1.00
0.00 0.25 0.50 0.75 1.00
0.00 0.25 0.50 0.75 1.00
0.00 0.25 0.50 0.75 1.00
0.00 0.25 0.50 0.75 1.00
0.00 0.25 0.50 0.75 1.00
DNAm


9)

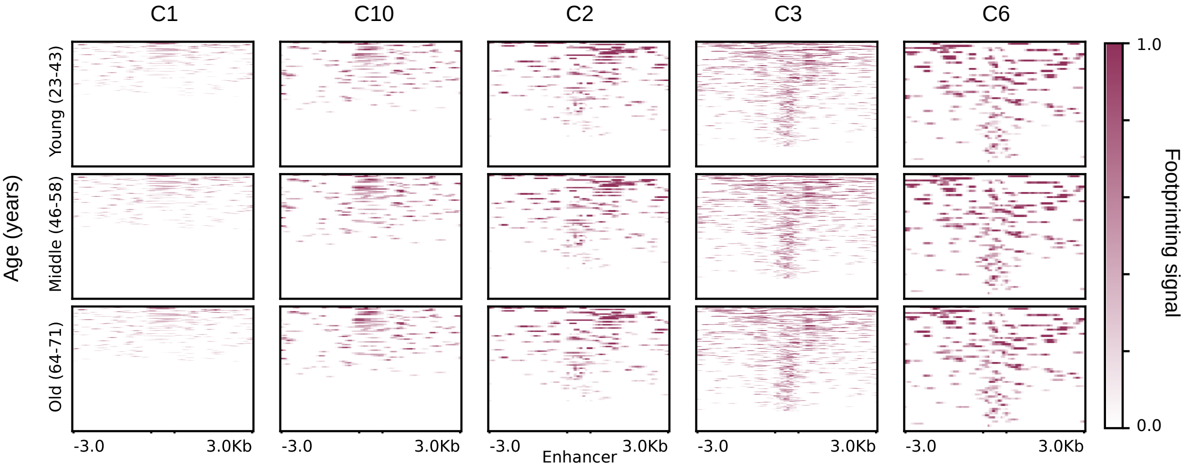


C1
C10
C2
C3
C6
Age (years)
Young (23-43)
Middle (46-58)
Old (64-71)
-3.0 3.0Kb
-3.0 3.0Kb
-3.0 3.0Kb
-3.0 3.0Kb
-3.0 3.0Kb
Enhancer
1.0
0.0
Footprinting signal


10)

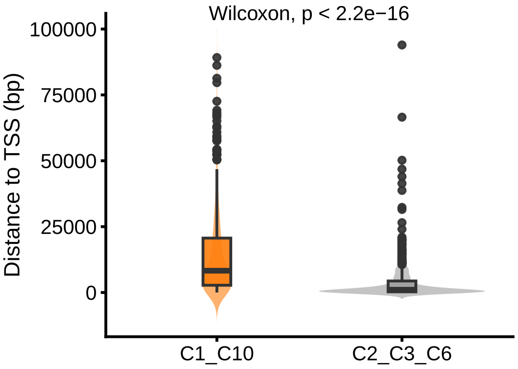


Wilcoxon, p < 2.2e−16
Distance to TSS (bp)
100000
75000
50000
25000
0
C1_C10
C2_C3_C6


11)

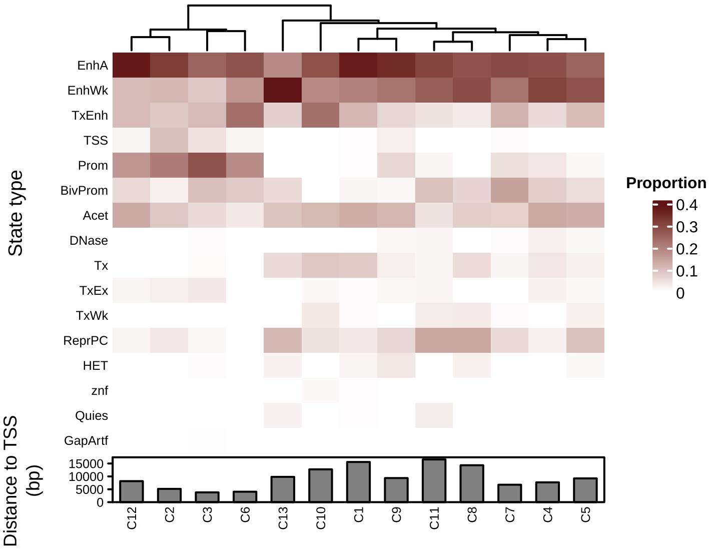


State type
EnhA
EnhWk
TxEnh
TSS
Prom
BivProm
Acet
DNase
Tx
TxEx
TxWk
ReprPC
HET
znf
Quies
GapArtf
Proportion
0.4
0.3
0.2
0.1
0
Distance to TSS (bp)
15000
10000
5000
0
C12
C2
C3
C6
C13
C10
C1
C9
C11
C8
C7
C4
C5

### Supplementary Fig. 12, Supplementary Fig. 13, Supplementary Fig. 14, Supplementary Fig. 15, Supplementary Fig. 16

12)

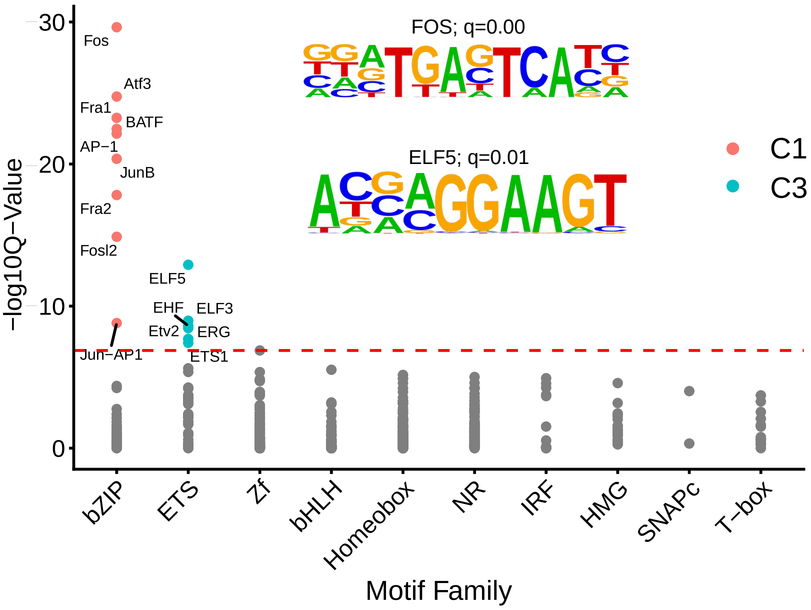

−log10Q−Value
−30
−20
−10
0
Fos
Atf3
Fra1
BATF
AP−1
JunB
Fra2
Fosl2
Jun−AP1
ELF5
EHF
ELF3
Etv2
ERG
ETS1
FOS; q=0.00
ELF5; q=0.01
C1
C3
bZIP
ETS
Zf
bHLH
Homeobox
NR
IRF
HMG
SNAPc
T−box
Motif Family


13)

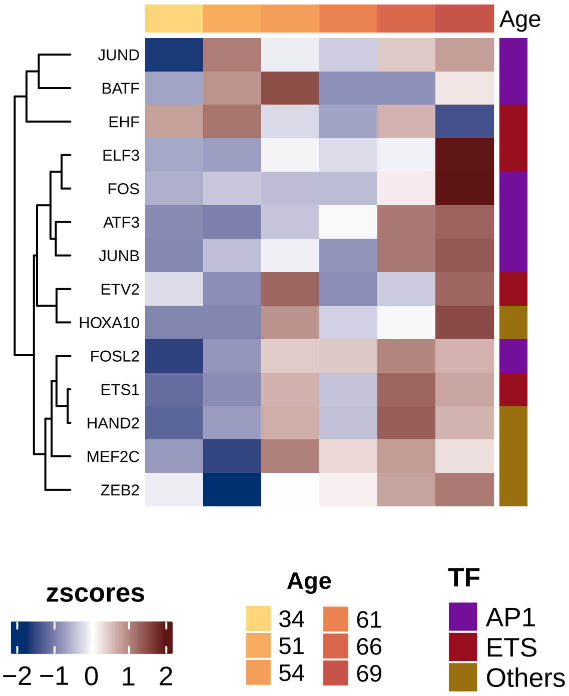

Age
JUND
BATF
EHF
ELF3
FOS
ATF3
JUNB
ETV2
HOXA10
FOSL2
ETS1
HAND2
MEF2C
ZEB2
zscores
−2 −1 0 1 2
Age
34
51
54
61
66
69
TF
AP1
ETS
Others


14)

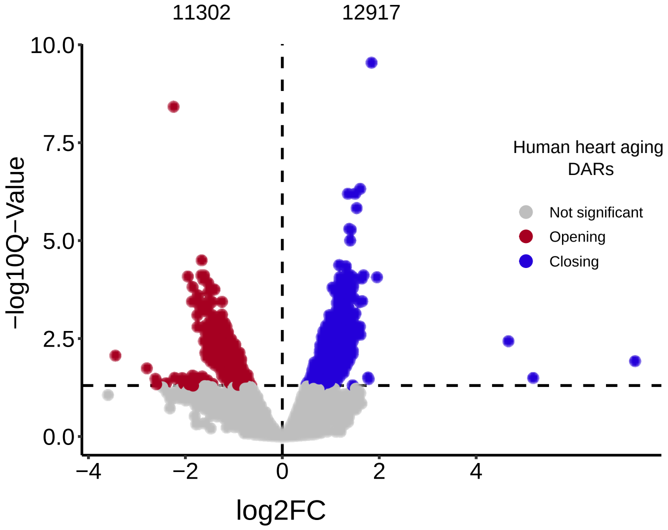

11302
12917
−log10Q−Value
10.0
7.5
5.0
2.5
0.0
Human heart aging DARs
Not significant
Opening
Closing
−4 −2 0 2 4
log2FC


15)

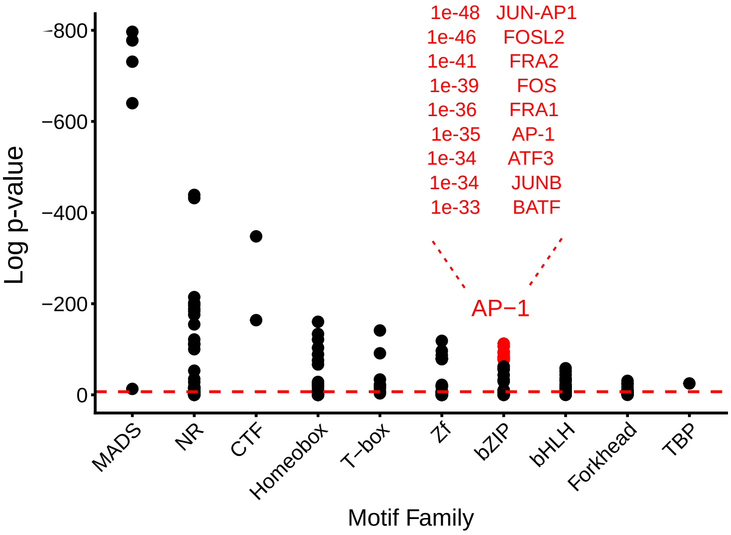

Log p-value
−800
−600
−400
−200
0
1e-48 JUN-AP1
1e-46 FOSL2
1e-41 FRA2
1e-39 FOS
1e-36 FRA1
1e-35 AP-1
1e-34 ATF3
1e-34 JUNB
1e-33 BATF
AP−1
MADS
NR
CTF
Homeobox
T−box
Zf
bZIP
bHLH
Forkhead
TBP
Motif Family


16)

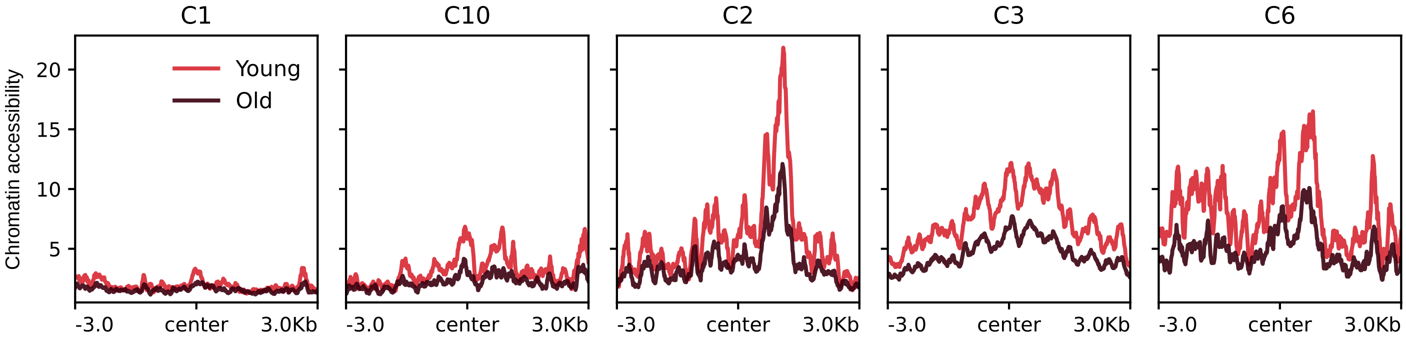

Chromatin accessibility
20
15
10
5
C1
Young
Old
-3.0 center 3.0Kb
C10
-3.0 center 3.0Kb
C2
-3.0 center 3.0Kb
C3
-3.0 center 3.0Kb
C6
-3.0 center 3.0Kb

### Supplementary Fig. 17, Supplementary Fig. 18, Supplementary Fig. 19

17)

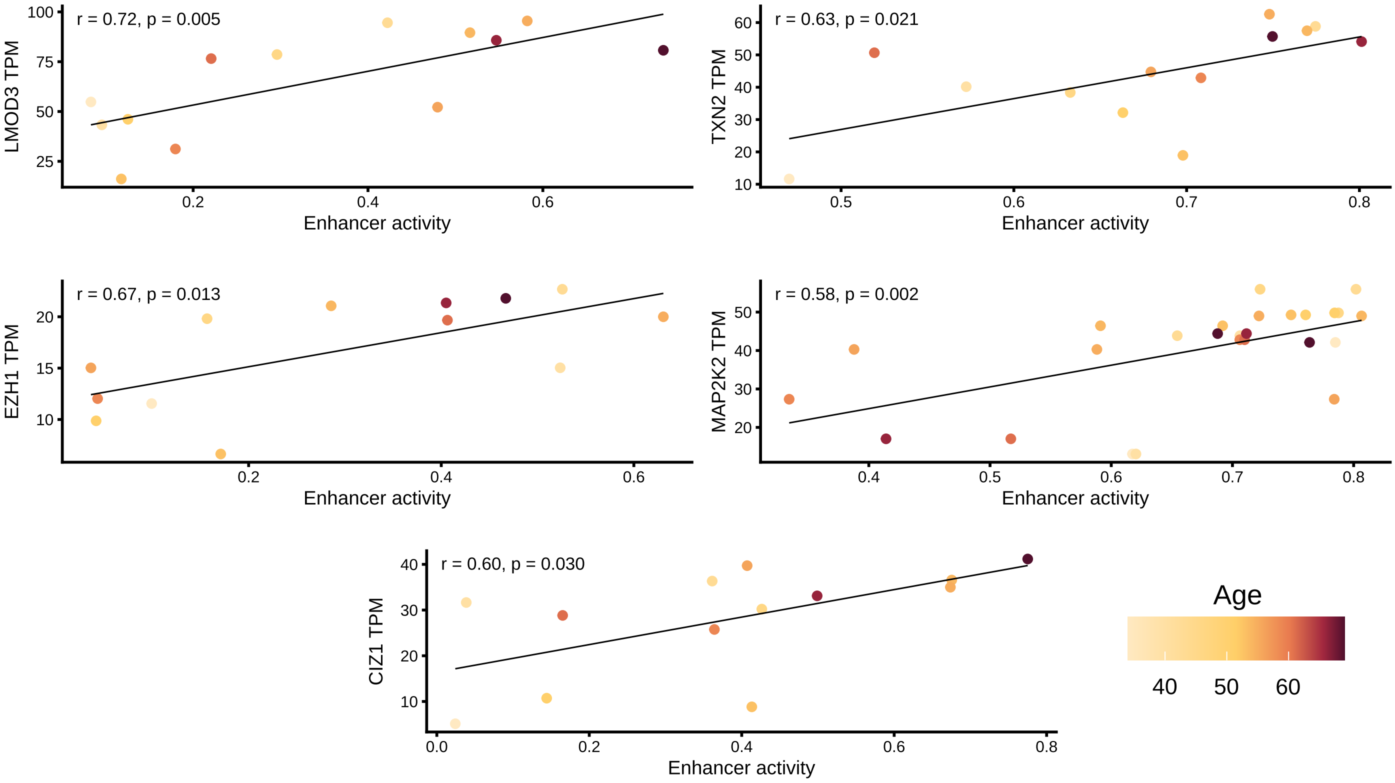

r = 0.72, p = 0.005
LMOD3 TPM
25 50 75 100
0.2 0.4 0.6
Enhancer activity
r = 0.63, p = 0.021
TXN2 TPM
10 20 30 40 50 60
0.5 0.6 0.7 0.8
Enhancer activity
r = 0.67, p = 0.013
EZH1 TPM
10 15 20
0.2 0.4 0.6
Enhancer activity
r = 0.58, p = 0.002
MAP2K2 TPM
20 30 40 50
0.4 0.5 0.6 0.7 0.8
Enhancer activity
r = 0.60, p = 0.030
CIZ1 TPM
10 20 30 40
0.0 0.2 0.4 0.6 0.8
Enhancer activity
Age
40 50 60


18)

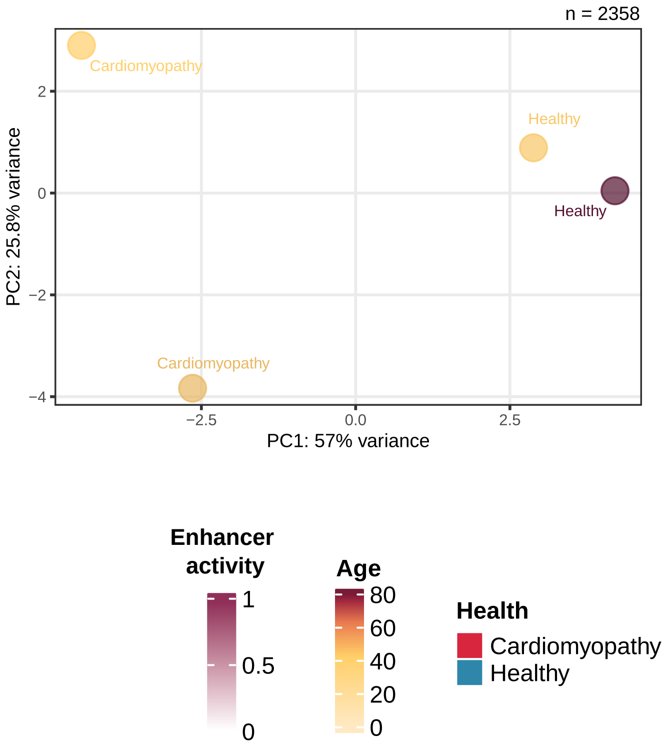

n = 2358
Cardiomyopathy
Healthy
Healthy
Cardiomyopathy
PC2: 25.8% variance
2 0 −2 −4
−2.5 0.0 2.5
PC1: 57% variance
Enhancer activity
1 0.5 0
Age
80 60 40 20 0
Health
Cardiomyopathy
Healthy


19)

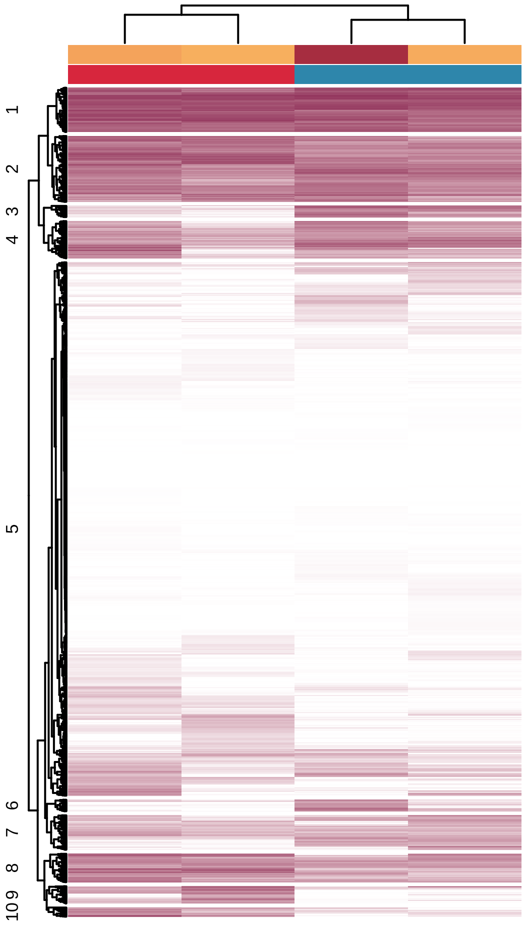

1
2
3
4
5
6
7
8
9
10

### Supplementary Fig. 20, Supplementary Fig. 21

20)

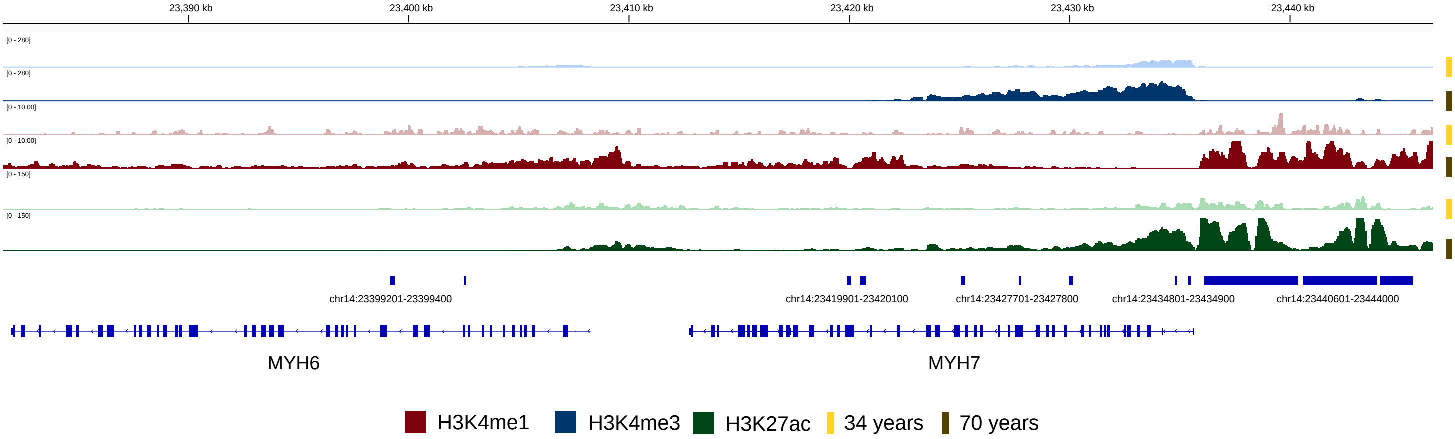

23,390 kb
23,400 kb
23,410 kb
23,420 kb
23,430 kb
23,440 kb
[0 - 280]
[0 - 280]
[0 - 10.00]
[0 - 10.00]
[0 - 150]
[0 - 150]
chr14:23399201-23399400
chr14:23419901-23420100
chr14:23427701-23427800
chr14:23434801-23434900
chr14:23440601-23444000
MYH6
MYH7
H3K4me1
H3K4me3
H3K27ac
34 years
70 years


21)

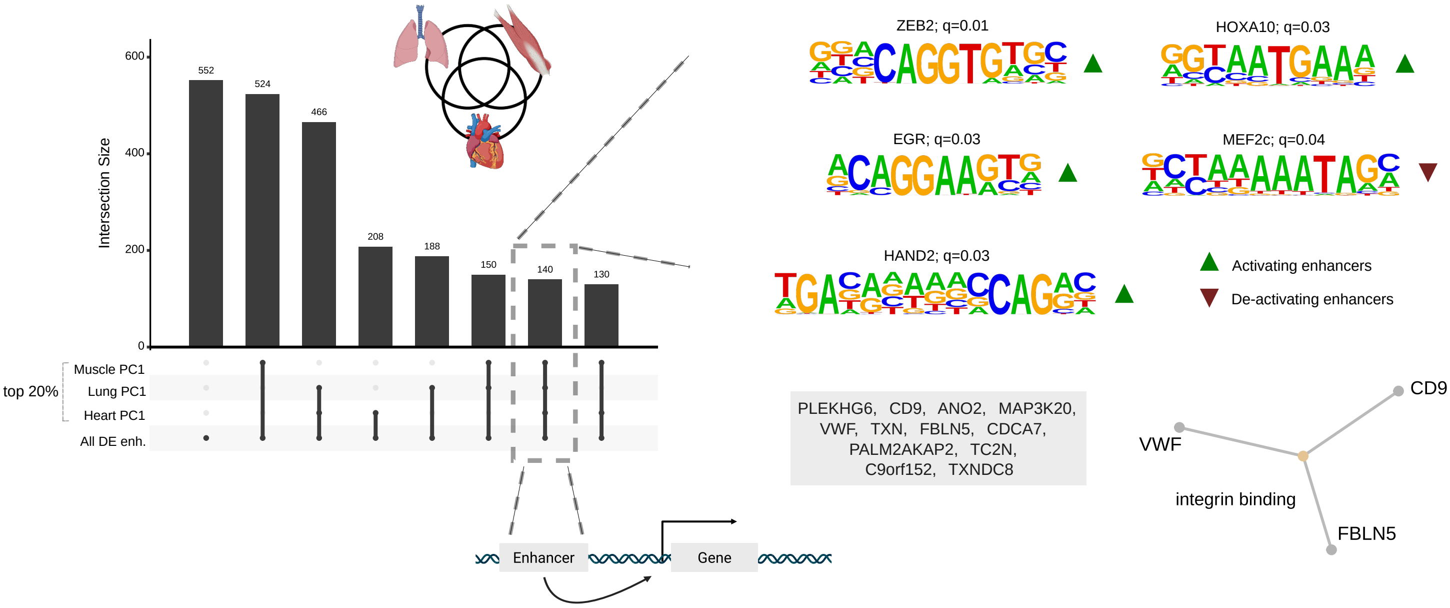

Intersection Size
600
400
200
0
552
524
466
208
188
150
140
130
top 20%
Muscle PC1
Lung PC1
Heart PC1
All DE enh.
Enhancer
Gene
ZEB2; q=0.01
HOXA10; q=0.03
EGR; q=0.03
MEF2c; q=0.04
HAND2; q=0.03
Activating enhancers
De-activating enhancers
PLEKHG6, CD9, ANO2, MAP3K20,
VWF, TXN, FBLN5, CDCA7,
PALM2AKAP2, TC2N,
C9orf152, TXNDC8
CD9
VWF
integrin binding
FBLN5
